# Complementary Phages with Overlapping Host Ranges but Distinct Resistance Phenotypes Suppress Resistance Emergence in *Vibrio parahaemolyticus*

**DOI:** 10.64898/2026.12.02.770770

**Authors:** Muhammad Janees Imdad, Hafsa Khalid, Huan Li, Lei Zhu, Yong Zhao, Zhaohuan Zhang, Pradeep Kumar Malakar

**Affiliations:** College of Food Science and Technology, Shanghai Ocean University, 999# Hu Cheng Huan Road, Shanghai 201306, China; International Research Center for Food and Health, Shanghai Ocean University, 999# Hu Cheng Huan Road, Shanghai 201306, China; Laboratory of Quality & Safety Risk Assessment for Aquatic Products on Storage and Preservation (Shanghai), Ministry of Agriculture and Rural Affairs, 999# Hu Cheng Huan Road, Shanghai, 201306, China; Shanghai Engineering Research Center of Aquatic-Product Processing & Preservation, 999# Hu Cheng Huan Road, Shanghai, 201306, China

**Keywords:** *Vibrio parahaemolyticus*, bacteriophage, phage cocktail, O3:K6, capsular polysaccharide, phage resistance

## Abstract

Excessive use of antibiotics in aquaculture and animal food production has increased concerns over antibiotic resistance. This highlights the potential of bacteriophages as promising antimicrobial alternatives. However, narrow host range and phage resistance remain important limitations. Here, we characterized two lytic phages, PK_4 and PK_10, active against clinically relevant ST3 O3:K6 *Vibrio parahaemolyticus* isolates. Both phages effectively lysed all 18 ST3 O3:K6 *V. parahaemolyticus* isolates included in the analysis. Notably, despite overlapping host ranges, PK_4 and PK_10 showed no cross-resistance; resistant variants to PK_4 remained susceptible to PK_10 and vice versa, suggesting distinct routes to resistance. The phage cocktail performed significantly better in controlling phage resistance than individual treatments, thereby substantially increasing the depth of phage activity. Resistance-associated mutations against both phages repeatedly implicated genes within the same approximately 28.6-kb KL6-associated surface-polysaccharide region, suggesting the potential involvement of this genetic locus in resistance emergence to PK_4 and PK_10. Comparative genomic analysis of clinical isolates revealed lineage-associated variation within this region between susceptible and resistant isolates. Comparative genomics and taxonomic analyses revealed a close relationship of PK_4 to a previously discovered phage lineage reported in 2014, whereas PK_10 was genomically distinct, fulfilling the criteria for a novel genus. The presence of a putative depolymerase suggested polysaccharide-degrading activity for PK_10. Together, these findings support this complementary phage combination as a promising strategy for the biocontrol of ST3 O3:K6 *V. parahaemolyticus* while limiting resistance emergence.

## 1. Introduction

*Vibrio parahaemolyticus (V. parahaemolyticus)* is among the major seafood associated bacterial pathogens. Its infections are associated frequently with the consumption of raw or undercooked seafood. In addition to gastroenteritis, it can also cause wound infection and septicemia in immunocompromised persons (Letchumanan et al., 2014).

Although the *V. parahaemolyticus* infections have been reported worldwide, but substantial burden and recurrent outbreaks have mostly been reported across Southeast Asia, as well as in Latin America along the pacific coast, particularly in Chile and Peru (Campbell et al., 2024). Moreover, outbreaks have been reported in North America, while an increase in infection rate has been documented in the temperate European coastal regions, including northwestern Spain (L. Chen et al., 2023; Fleischmann et al., 2022; Tapia-Poza et al., 2025). The recent pattern of infections highlights an expanding geographic relevance of *V. parahaemolyticus* as a seafood pathogen.

A growing concern is the rising ocean temperature due to global warming which may facilitate an increase in the abundance of this pathogen, causing a surge in infections in previously less affected areas (Ahmadi et al., 2025; Chapman et al., 2026; Fleischmann et al., 2022; Tapia-Poza et al., 2025). In addition to its implications to public health, *V. parahaemolyticus* can also cause serious diseases in shrimps and other commercially valuable aquaculture species, contributing to considerable losses to the aquaculture sector (Algammal et al., 2025; S. Liu et al., 2023). The other major problem is the irrational use of antibiotics in aquaculture, contributing to the emergence and spread of antimicrobial resistance (AMR) in bacteria, including *V. parahaemolyticus* (Elmahdi et al., 2016; Fu et al., 2022; Shen et al., 2026; Vandeputte et al., 2024). This emphasized the need for alternative strategies, among which, phage therapy is a promising and highly specific approach to counter AMR in bacterial pathogens including *V. parahaemolyticus* (Jun et al., 2014; Lee et al., 2023; Thammatinna et al., 2023; You et al., 2021).

Despite the growing number of bacteriophages reported against *V. parahaemolyticus*, their broader application is still limited by narrow host range and the rapid emergence of phage resistance. In several previous studies, the host range profiling of the phages has been performed using isolates with limited genomic characterization (Hsu et al., 2025; Jang et al., 2022; Lee et al., 2023; Lesen et al., 2025; B. Liu, Zheng, Quan, et al., 2022; Thammatinna et al., 2023; Wong et al., 2019; Yin et al., 2019; You et al., 2021; H. Zhang et al., 2018; J. Zhang et al., 2025). This makes it difficult to determine whether phage susceptibility is associated with a particular lineage or broadly distributed. Genetic markers or Lineage specific patterns of the host, linked to specific phage susceptibility, can be identified by in-depth analysis and integration of host genomic data with phage sensitivity. This approach would ultimately help in the selection of individual phages to develop effective phage cocktails.

Phage resistance is another major limitation to phage therapy, especially during the single phage treatments (N. Li et al., 2022; Yoo et al., 2024). Phage cocktails can offer a solution, but their effectiveness depend heavily on the appropriate selection of candidate phages and their extent of cross-resistance. Overall strain coverage can be broadened by combining phages with complementary host ranges, while the depth of activity and resistance suppression can be better achieved by incorporating multiple phages active against the same set of target isolates, but with distinct receptor or resistance requirements (Abedon et al., 2021; Kim et al., 2024; N. Li et al., 2022; Yoo et al., 2024).

In this study, we performed comprehensive genomic characterization of a *V. parahaemolyticus* host panel and investigated the genomic features, host-range patterns, and biocontrol potential of two lytic bacteriophages, vB_Vp_PK_4 (PK_4) and vB_Vp_PK_10 (PK_10), isolated from a seafood market in Shanghai, China. Both phages represent biologically interesting genomic backgrounds. The genome of PK_4 was found closely related to a previously isolated phage in 2014, suggesting a long-term prevalence of this specific phage lineage in the local environment. In contrast, PK_10, possessing putative depolymerase, represent a distinct and novel lineage with no related phage identified at the genus level. Both Phages showed overlapping susceptibility against a specific group of *V. parahaemolyticus* isolates belonging to ST3 O3:K6 serotype, and when combined together they substantially increased the depth of activity by significantly suppressing bacterial resistance. Together, these characteristics provide strong rationale for studying and comparing their biocontrol potential individually and as a cocktail.

## 2. Material and Methods

### 2.1. Bacterial strains and culture conditions

A panel of 24 clinical *V. parahaemolyticus* isolates maintained in our laboratory was used for host-range analysis. The isolates were originally recovered from fecal samples of patients with acute diarrhea or gastroenteritis at different hospitals in Shanghai, China. Before experimental use, the isolates were biochemically characterized using the HBI *V. parahaemolyticus* identification strip (HBIG02-1; Qingdao Hope Bio-Technology Co., Ltd., China). Molecular characterization was performed by PCR targeting the *tlh, tdh,* and *trh* genes using previously described primers (Bej et al., 1999). Species identity and genomic characteristics were further assessed through whole-genome sequencing and bioinformatic analyses. Additional reference strains representing *V. parahaemolyticus*, closely related vibrio species, and non-vibrio enteric bacteria were included. Detailed information on the bacterial strains used and their susceptibility to phages PK_4 and PK_10 is enclosed in Table 1.

**Table 1.** Bacterial strains used for the host range analysis.

| **Bacterial species** | **Isolate/strain** | **Source** | **PK_4 EOP<sup>a</sup>** | **PK_10 EOP<sup>a</sup>** |
|---|---|---|---|---|
| *Vibrio parahaemolyticus* | VP33 | Laboratory collection, clinical | 1.00 ± 0.00 | 1.00 ± 0.00 |
| *Vibrio parahaemolyticus* | VP55 | Laboratory collection, clinical | 0.76 ± 0.15 | 0.84 ± 0.07 |
| *Vibrio parahaemolyticus* | VP47 | Laboratory collection, clinical | 0.69 ± 0.07 | 0.78 ± 0.05 |
| *Vibrio parahaemolyticus* | VP28 | Laboratory collection, clinical | 0.59 ± 0.14 | 0.62 ± 0.15 |
| *Vibrio parahaemolyticus* | VP71 | Laboratory collection, clinical | 0.88 ± 0.09 | 0.76 ± 0.07 |
| *Vibrio parahaemolyticus* | VP42 | Laboratory collection, clinical | 0.47 ± 0.07 | 0.51 ± 0.11 |
| *Vibrio parahaemolyticus* | VP34 | Laboratory collection, clinical | 0.69 ± 0.05 | 0.48 ± 0.07 |
| *Vibrio parahaemolyticus* | VP16 | Laboratory collection, clinical | 0.84 ± 0.08 | 0.74 ± 0.09 |
| *Vibrio parahaemolyticus* | VP21 | Laboratory collection, clinical | 0.59 ± 0.08 | 0.65 ± 0.12 |
| *Vibrio parahaemolyticus* | VP22 | Laboratory collection, clinical | 0.88 ± 0.06 | 0.84 ± 0.09 |
| *Vibrio parahaemolyticus* | VP27 | Laboratory collection, clinical | 1.20 ± 0.12 | 0.94 ± 0.08 |
| *Vibrio parahaemolyticus* | VP45 | Laboratory collection, clinical | 0.58 ± 0.06 | 0.71 ± 0.16 |
| *Vibrio parahaemolyticus* | VP19 | Laboratory collection, clinical | 0.94 ± 0.11 | 0.72 ± 0.15 |
| *Vibrio parahaemolyticus* | VP38 | Laboratory collection, clinical | 1.08 ± 0.11 | 0.91 ± 0.15 |
| *Vibrio parahaemolyticus* | VP89 | Laboratory collection, clinical | 0.66 ± 0.08 | 0.74 ± 0.18 |
| *Vibrio parahaemolyticus* | VP90 | Laboratory collection, clinical | 0.86 ± 0.12 | 0.89 ± 0.15 |
| *Vibrio parahaemolyticus* | VP37 | Laboratory collection, clinical | 0.75 ± 0.07 | 0.55 ± 0.14 |
| *Vibrio parahaemolyticus* | VP29 | Laboratory collection, clinical | 0.81 ± 0.07 | 0.78 ± 0.21 |
| *Vibrio parahaemolyticus* | VP20 | Laboratory collection, clinical | ND | ND |
| *Vibrio parahaemolyticus* | VP41 | Laboratory collection, clinical | ND | ND |
| *Vibrio parahaemolyticus* | VP100 | Laboratory collection, clinical | ND | ND |
| *Vibrio parahaemolyticus* | VP46 | Laboratory collection, clinical | ND | ND |
| *Vibrio parahaemolyticus* | VP49 | Laboratory collection, clinical | ND | ND |
| *Vibrio parahaemolyticus* | VP97 | Laboratory collection, clinical | ND | ND |
| *Vibrio fluvialis* | SHMCC D81441 | SHMCC | ND | ND |
| *Salmonella* Typhimurium | ATCC 14028 | ATCC | ND | ND |
| *Salmonella* Enteritidis | CMCC(B) 50335 | CMCC | ND | ND |
| *Escherichia coli* | ATCC 25922 | ATCC | ND | ND |
| *Vibrio alginolyticus* | CICC 10484 | CICC | ND | ND |
| *Vibrio vulnificus* | CICC 21615 | CICC | ND | ND |
| *Vibrio parahaemolyticus* | ATCC 17802 | ATCC | ND | ND |
| *Vibrio parahaemolyticus* | ATCC 33847 | ATCC | ND | ND |

<sup>a</sup> EOP, efficiency of plating, calculated as the phage titer obtained on each test strain divided by the titer obtained on the reference host *V. parahaemolyticus* VP33. Values are presented as mean ± SD of three measurements (n = 3). ND, no detectable plaque formation. ATCC, American Type Culture Collection; CICC, China Center of Industrial Culture Collection; CMCC, China Medical Culture Collection; SHMCC, Shanghai Microbial Culture Collection.

### 2.2. Bacteriophage isolation, purification, and amplification

Bacteriophages PK_4 and PK_10 were isolated from samples collected from different seafood markets in Shanghai, China. Samples where processed using an enrichment-based approach as given in a previous study, with slight modifications (Tan et al., 2021). Briefly, samples were homogenized in alkaline peptone water (APW, Haibo Microbial, China), centrifuges at 12000 rpm for 10 minutes, and the supernatant was sequentially filtered through 0.45µm and 0.22µm membrane filters (Biosharp Life Sciences, Hefei, China). The filtrates were enriched with logarithmic-phase *V. parahaemolyticus* VP33 (VP33), OD_600_ value ≈ 0.6 (approximating 10⁸ CFU/mL), for 6 h at 37 °C with shaking at 180 rpm. Subsequently, the cultures were centrifuged and filtered through 0.22 µm filters. Filtrates were then screened for the presence of phage activity by spot assays and plaque assay using double-layer agar method (Kropinski et al., 2009). Individual plaques were picked and subjected to five successive rounds of plaque purification. For amplification, purified phages were propagated on VP33 using webbed double-layer agar plates and recovered with SM buffer (100 mM NaCl, 10 mM MgSO₄·7H₂O, and 50 mM Tris-HCl, pH 7.5). The recovered lysates were clarified by centrifugation and 0.22-µm filtration, followed by precipitation with 10% (w/v) PEG 8000 in the presence of 1 M NaCl at 4 °C overnight. PEG concentrated phage preparations were resuspended in SM buffer and further purified by cesium chloride density gradient ultracentrifugation at 78,500 ×g for 2 h at 4 °C. Following centrifugation, the visible phage-containing bands were carefully collected and dialyzed against SM buffer at 4 °C with three buffer changes. Purified Phage suspensions were stored at 4 °C for routine experimental use, while for prolong storage, aliquots supplemented with 15% (v/v) glycerol were prepared and stored at −80 °C.

### 2.3. Transmission electron microscopy

Purified phage preparations were examined by transmission electron microscopy (TEM) using a Talos F200X microscope (FEI/Thermo Fisher Scientific, USA), following standard negative-staining procedures with minor modifications (Ackermann, 2009). Briefly, phage suspensions were adsorbed onto carbon-coated copper grids for approximately 5 min, negatively stained with 2% (w/v) phosphotungstic acid (PTA, pH 7.0) for 1 min, and air-dried before imaging. Micrographs were acquired at an accelerating voltage of 120 kV. Virion morphology was examined, and capsid and tail dimensions were determined using Fiji (ImageJ; National Institutes of Health, USA).

### 2.4. Environmental stability

Phage stability under different pH and temperature conditions was evaluated using approximately 3 × 10⁷ PFU/mL phage suspensions in SM buffer. Phage suspensions were incubated at 4, 25, 37, 50, 60, and 70 °C for 1 h for thermal stability, and for the pH stability, SM buffer was adjusted to pH 2–12 using HCl or NaOH and the samples were incubated for 1 h at 37 °C. Residual phage titers following each treatment were determined using double-layer agar plaque assay with VP33 as the host. All experiments were performed in triplicate.

### 2.5. One-step growth assay

One step growth assay was performed using logarithmic phase VP33, following previously described methods with minor modifications (Hyman & Abedon, 2009; Kropinski, 2018). Briefly, bacterial cultures were infected separately with PK_4 or PK_10 at a lower MOI of 0.01 and allowed to adsorb for 8 min at 37 °C. The cultures were then centrifuged, washed twice, and resuspended in fresh TSB supplemented with 2.5% NaCl to remove unabsorbed phage particles. This suspension was then subsequently diluted (1:1000) into 50 mL of prewarmed medium and incubated at 37 °C with shaking.

Immediately, after the removal of unadsorbed phages, the infected cell suspension was serially diluted and directly plated with fresh VP33 cells to determine the initial concentration of infected centers. Samples were then collected at 5 minutes intervals, centrifuged, and phage titer in the supernatant was calculated using plaque assay. The latent period was defined as the interval from initial phage adsorption to the onset of the sustained increase in extracellular phage titer. Burst size was calculated as the net increase in phage titer between the pre-burst and plateau phases divided by the corresponding initial infective-center concentration. Experiments were performed independently three times, and data are presented as mean ±SD.

### 2.6. Phage adsorption and resistant-variant analysis

Adsorption efficiencies of PK_10 and PK_4 were estimated using VP33 as the host. Phage–bacterial suspensions were incubated at 37 °C at a multiplicity of infection (MOI) of 0.01 for 8, 15, and 20 min, followed by centrifugation at 8,000 ×g for 3 minutes. Unadsorbed phages in the supernatants were quantified by double-layer agar plaque assay. Phage only controls were included and processed identically.

To assess adsorption-based resistance associated changes, nine resistant variants (RVs) derived from PK_10, PK_4 and cocktail, three against each treatment, were examined. Single phage RVs were testes against their respective phages, whereas the RVs against the cocktail were challenge separately against both phages. Adsorption efficiency was estimated using [(C − T)/C] × 100, where C and T represent phage titers in the control and treatment, respectively. Results were expressed as mean ± SD of three biological replicates. Phage titers were analyzed using paired t-tests, while adsorption efficiencies of resistant variants were compared with those of the parental host using one-way ANOVA followed by Dunnett’s multiple-comparisons test.

### 2.7. Growth-inhibition and bacterial challenge assay

The antibacterial potential of PK_4 and PK_10 was estimated individually and in combination against the logarithmic-phase bacterial hosts. Bacterial cultures at approximately 1.5 × 10^6^ CFU/mL were treated with PK_10 and PK_4 at input MOI of 10. For the cocktail treatment, both phages were combined at an equal PFU ration, contributing an MOI of 5 to the total MOI of 10. Untreated bacterial cultures served as controls. Growth inhibition assay was performed in 96-well microplates with a final volume of 200 μL per well. Plates were incubated at 37 °C with orbital shaking at 180 rpm, and OD₆₀₀ values were measured at time points 0, 2, 4, 6, 8, 12, 16, 20, and 24 h using a Varioskan LUX Multimode Microplate Reader (Thermo Fisher Scientific, Vantaa, Finland). At 24 h endpoint, viable bacterial counts were quantified using spread plate on TCBS agar (Haibo Microbial, China). Surviving bacterial colonies were subsequently screened for respective phage or cocktail susceptibility using spot assay. Infectious phage titers at 24 h were also determined by the double-layer agar plaque assay. In the cocktail treatments, PK_4 and PK_10 were enumerated separately based on their distinct plaque morphologies. VP33, the original host used for phage isolation, was selected as the representative host for detailed kinetics analyses. Comparable growth inhibition assays were also performed with additional ST3 phage susceptible isolates. All experiments were repeated independently three times.

### 2.8. Bacteriophage Genomic analysis

#### 2.8.1. Genome sequence analysis and annotation

Genomic DNA from PK_4 and PK_10 was sequenced using Illumina NovaSeq platform with paired-end 150-bp reads. Raw reads were quality assessed using FastQC v0.12.1 and MultiQC v1.35 (Ewels et al., 2016) followed by adaptor removal and quality trimming. High quality reads were de novo assembled using SPAdes v3.12.0 (Bankevich et al., 2012). Assembly quality was evaluated by mapping sequencing reads back to their respective assembled genomes using Bowtie2 v2.5.5 (Langmead & Salzberg, 2012), with genome coverage and sequencing depth were assessed using SAMtools v1.24 (H. Li et al., 2009). Genome completeness and potential contamination were evaluated using CheckV v1.1.1 (Nayfach et al., 2021).

Genome annotation was performed using Pharokka v1.10.1 with the Pharokka v1.8.0 database (Bouras et al., 2023). Protein coding sequences were predicted using PHANOTATE (McNair et al., 2019) and functionally annotated against the PHROGs database (Terzian et al., 2021). CRISPR, tmRNA, tRNA related features were screened using the corresponding tools integrated into Pharokka. Antimicrobial-resistance and virulence-associated genes were screened against CARD (Alcock et al., 2023) and VFDB (B. Liu, Zheng, Zhou, et al., 2022), respectively. Phage lifestyle was predicted using BACPHLIP (Hockenberry & Wilke, 2021), and both genomes were further examined for genes associated with lysogeny, integration, and excision. Genome maps were generated using Proksee (Grant et al., 2023).

#### 2.8.2. *In silico* prediction of a putative PK_10 depolymerase

PK_10 indicated a potential depolymerase activity, as inferred from the expanding halos around its plaques. The genes within its structural region were examined for encoding candidate polysaccharide hydrolyzing proteins. An 848 amino acid long hypothetical protein encoded by PK_10 CDS_0048 was analyzed using BLASTp (Camacho et al., 2009), HHpred (Zimmermann et al., 2018), and NCBI conserved Domain Search (Marchler-Bauer et al., 2017). On the basis of genomic context, sequence homology, predicted structural similarity, and plaque morphology this region was assigned as a putative depolymerase.

#### 2.8.3. Comparative Phage genomics and taxonomic analysis

VIRIDIC (Moraru et al., 2020) was used to assess the genome-wide relationship of PK_4 and PK_10 against a curated dataset of 34 previously reported *V. parahaemolyticus* phage genomes. Pairwise intergenomic similarity was interpreted by retaining the default 95% and 70% thresholds for species and genus level clustering, respectively.

PK_4 and PK_10 genomes were also search against the public viral databased using BLASTn (Camacho et al., 2009) and ICTV TaxaBLAST for expanding the taxonomic comparison beyond the phages infecting only the *V. parahaemolyticus*. The closest related genomes, identified irrespective of the host, were compared subsequently using VIRIDIC.

### 2.9. Host range and efficiency of plating

Host range of PK_4 and PK_10 was evaluated against the host panel listed in Table 1. Phage activity was initially screened using spot assay with 10 μL aliquots of serially diluted phage suspensions were spotted onto soft agar (0.5% agar) overlays prepared using logarithmic phase culture of each test strain. Plates were incubated at 37 °C overnight and examined for plaque formation. For susceptible strains, the efficiency of plating (EOP) was calculated by the double-layer agar plaque assay and determined as the phage titer obtained on the test strain divided by that obtained on the reference host, VP33. All assays were performed in triplicate, and EOP values are presented as mean ±SD.

### 2.10. Whole genome sequencing analysis of bacterial host panel

#### 2.10.1. Genomic characterization of the bacterial host panel

24 clinical *V. parahaemolyticus* isolates included in the host panel were whole genome sequenced using Illumina paired-end 150-bp reads. FastQC v0.12.1 and MultiQC v1.35 (Ewels et al., 2016) were used for quality assessment of the raw reads, which were subsequently trimmed and filtered using fastp v1.3.6 (S. Chen et al., 2018) and screened for taxonomic consistency using Kraken2 v2.17.1 (Wood et al., 2019). SPAdes v4.3.0 (Bankevich et al., 2012) was used for de novo assembly of the cleaned reads. Assembly quality was estimated using CheckM2 v1.1.0 (Chklovski et al., 2023) and QUAST v5.3.0 (Gurevich et al., 2013) before annotating the genomes using Bakta v1.12.1 (Schwengers et al., 2021).

Multilocus sequence typing was performed using mlst v2.35.0 with the PubMLST *V. parahaemolyticus* scheme (Jolley et al., 2018). Virulence associated genes were screened using ABRicate v1.4.0 (Seemann T. ABRicate, v1.4.0. Software repository) against VFDB (B. Liu, Zheng, Zhou, et al., 2022), while the AMRFinderPlus v4.2.7 (Feldgarden et al., 2021) was used for identification of antimicrobial-resistance determinants. Kaptive v3.1.0 (Van Der Graaf-van Bloois et al., 2023) and the curated *V. parahaemolyticus* O/K locus databases were used to genotype O and K antigen biosynthesis loci. Isolates which were genomically assigned as OL3-or-OL13 were further examined by slide agglutination test using O and K specific antisera (Denka Seiken Co., Ltd., Tokyo, Japan).

#### 2.10.2. Genome-wide relatedness analysis

Genomic relatedness of the 24 clinical *V. parahaemolyticus* isolates was evaluated using Mashtree v1.4.6 based on Mash v2.3 genome-distance estimates (Ondov et al., 2016). The resulting tree was visualized together with sequence type, O/K background, major AMR and virulence determinants, and PK_4/PK_10 susceptibility phenotype. As the analysis was based on Whole genome mash distances, therefore, the topology should be interpreted as a genome wide relatedness tree rather than a formal phylogenetic reconstruction.

### 2.11. Genomic analysis of phage-resistant variants

#### 2.11.1. Resistant variants sequence analysis

The parenteral VP33 and nine independently selected resistant variants of VP33 against PK_4, PK_10, and cocktail, three variants for each treatment, were analyzed by comparative whole genome sequencing. Quality-filtered Illumina reads were aligned to the complete VP33 reference genome using BWA-MEM v0.7.19 (H. Li & Durbin, 2009) and processed with SAMtools v1.24 (Danecek et al., 2021). BCFtools v1.24 (Danecek et al., 2021) under haploid settings was used to call the SNPs and small indels with high-confidence variants defined using QUAL ≥30, depth ≥20, and an alternative-allele fraction ≥0.90. The same workflow was used to analyze the parental VP33 reads to exclude recurrent artifacts and pre-existing polymorphisms. Major candidate variants were further checked against the corresponding de novo assemblies. Assembly-based breakpoint analysis and read depth pattern were further used to separately assess the larger structural alterations.

#### 2.11.2. Comparative analysis of the VP33 KL6-associated surface-polysaccharide region

Resistance associated mutations were accumulated in the genes located within the same broader capsular polysaccharide region (KL6), therefore this locus was subsequently compared across the 24 clinical *V. parahaemolyticus* host isolates. Reference sequence of KL6 from the Kaptive database was aligned to VP33 using BLAST+ v2.17.0 (Camacho et al., 2009). This defines a 28,613-bp region on chromosome 1 (216,988– 245,600 bp). This complete genetic locus along with its 25 annotated CDSs where compared against each genome assembly to determine homologous query coverage and nucleotide identity. Whole-region coverage was interpreted as aggregate homologous sequence representation rather than evidence of an intact contiguous KL6 locus.

### 2.12. Statistical analysis

GraphPad Prism v11.0 was used to perform the statistical analysis. Depending on the experimental design, data were analyzed using one- or two-way ANOVA with appropriate multiple-comparison tests, Welch’s ANOVA with Dunnett’s T3 correction, or two-way repeated-measures ANOVA with Geisser–Greenhouse correction. Bacterial and phage counts were log₁₀-transformed where appropriate, and AUC was calculated by trapezoidal integration. Two-sided Fisher’s exact test used to assess the association between genomic background and phage susceptibility. P value <0.05 was considered significant. Details of the specific statistics are provided in the corresponding figure legends.

## 3. Results

### 3.1. Isolation and initial characterization of PK_4 and PK_10

Two lytic bacteriophages, designated PK_4 and PK_10, were isolated from seafood market samples from Shanghai, China, using a clinical *V. parahaemolyticus* isolate VP33 (ST3, O3:K6) as the isolation host. Both phages produced clear and reproducible plaques on VP33, demonstrating distinct plaque morphologies. The plaques formed by PK_4 are relatively larger with a mean diameter of 4.8 ± 0.8 mm, while PK_10 produced plaques with smaller lytic centers (2.5 ±0.5 mm) surrounding by prominent translucent halos which expanded during incubation (Fig. 1A and B). Such time dependent expanding halos are commonly associated with phages encoding depolymerases with polysaccharide degrading activity. Therefore, PK_10 was further investigated for carrying putative depolymerase by genomic analysis.

**Figure 1.**
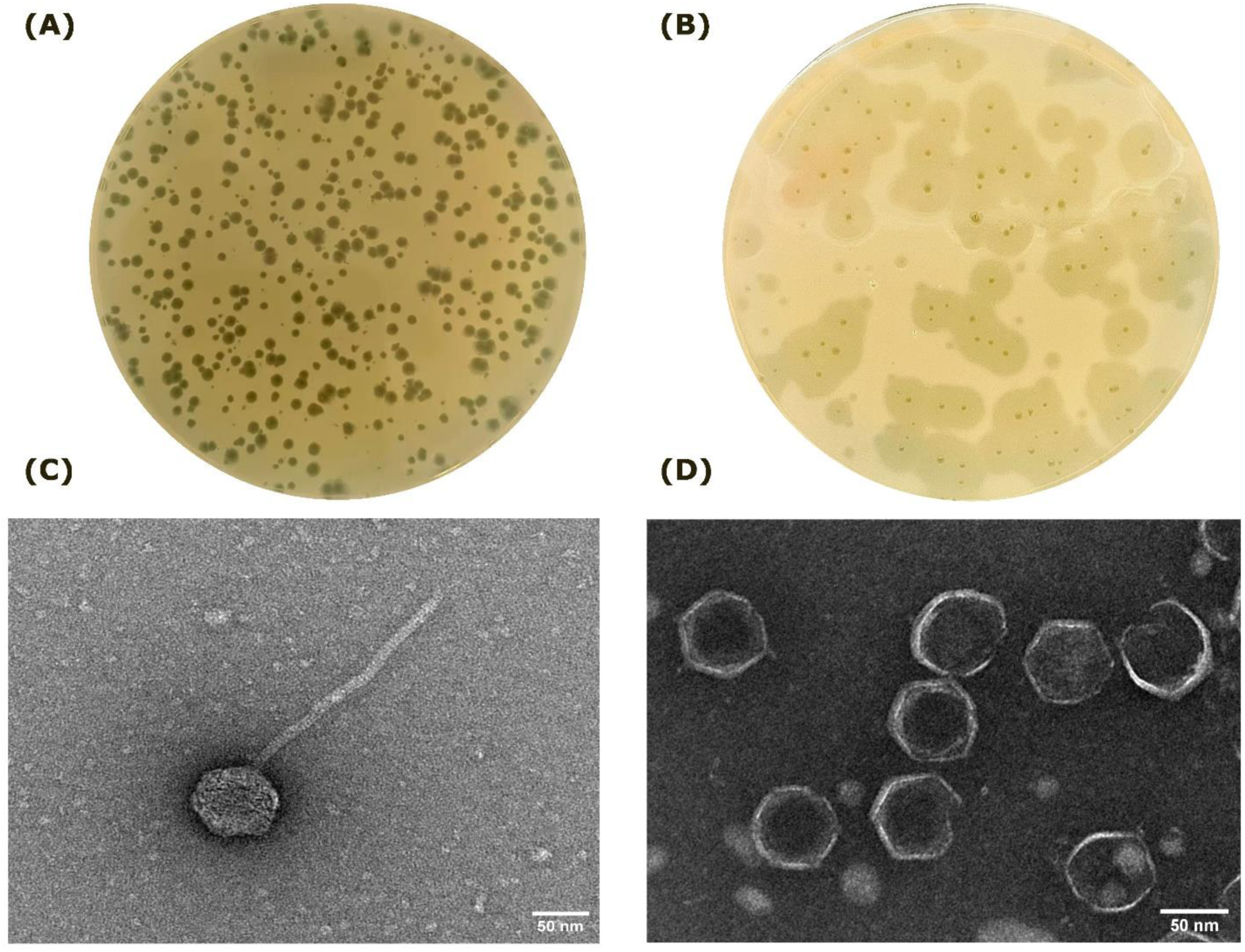
Plaque and virion morphology of bacteriophages. Representative plaque morphology of PK_4 (A) and PK_10 (B), and transmission electron micrographs of PK_4 (C) and PK_10 (D).

Transmission electron microscopy analysis revealed distinct virion morphologies for PK_4 and PK_10 (Fig. 1C and D). PK_4 possessed an isometric, polyhedral capsid measuring approximately 73.7 ± 5.9 nm in diameter and a long, flexible, non-contractile tail measuring 234.7 ±8.6 nm. In contrast, PK_10 displayed an isometric capsid measuring approximately 60.6 ± 3.3 nm in diameter, with no extended tail structure clearly resolved under the imaging conditions, suggesting a short-tailed morphology.

### 3.2. One-step growth kinetics and environmental stability

Both phages demonstrated distinct one step growth characteristics. PK_4 exhibited relatively shorter latent period of 20-25 minutes approximately, followed by a rapid increase in phage titer and attaining a stable plateau at around 40-50 minutes. The mean burst size of PK_4 was estimated to be 192.2 ± 17.4 PFU. In contrast, PK_10 showed relatively longer latent period, estimated to be approximately 40-45 minutes, followed by a progressive increase in phage titer reaching a plateau at 70–75 min. PK_10 produced a larger mean burst size of 333.2 ±9.7 PFU per infected cell (Fig. 2).

**Figure 2.**
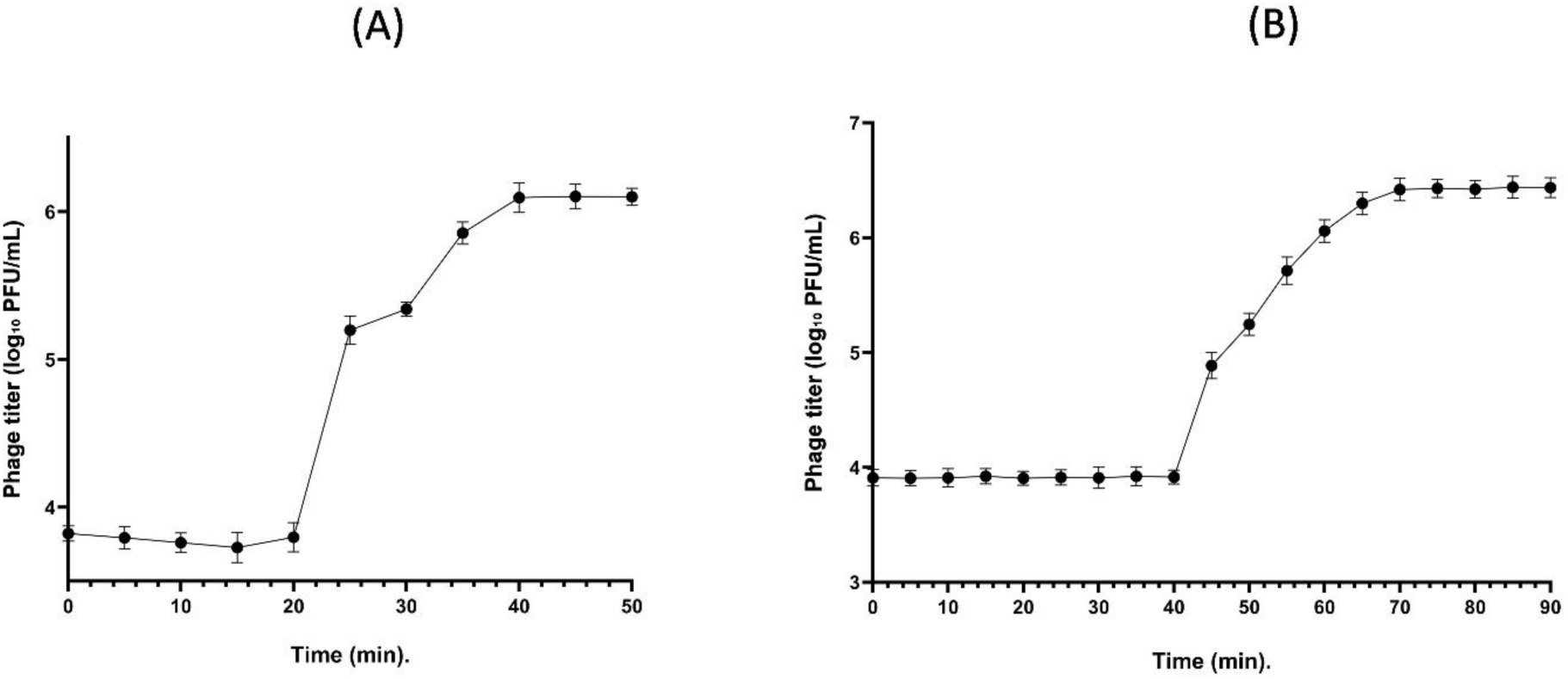
One-step growth curves of phages (A) PK_4 and (B) PK_10. Phage titers were determined at 5-min intervals and expressed as log₁₀ PFU/mL. Data represent mean ± SD from three independent experiments.

Two phages also different slightly in their thermal stability. PK_4 remained stable over a broad temperature range from 4 to 60 °C, before its activity declined sharply at 70 °C. PK_10 remain stable over 4 to 50 °C without any noticeable activity loss. At 50 °C, reduction in the activity was observed, while the complete loss of detectable activity was observed at 60 °C. both phages demonstrated a broad pH tolerance, retaining infectivity across pH 3 to 11. Exposure to more extreme acidic or alkaline conditions resulted in pronounced reduction in phage titer.

### 3.3. Phage adsorption and resistance-associated impairment

PK_4 and PK_10 exhibited distinct adsorption kinetics on parental *V. parahaemolyticus* VP-33. PK_4 adsorption increased from 59.97 ±4.92% at 8 min to 83.16 ±1.05% and 85.99 ±3.25% at 15 and 20 min, respectively. In contrast, PK_10 exhibited rapid adsorption, reaching 93.24 ±0.95% within 8 min and 95.31 ± 0.55% at 20 min.

In contrast, adsorption assays involving nine resistant variants (RVs) showed considerably impaired phage adsorption. All three PK_4 and three PK_10 RVs demonstrated significantly reduced adsorption of their respective phages compared with VP33. Similarly, all three cocktail RVs exhibited significantly impaired adsorption when challenged individually with PK_4 and PK_10. Notably, extracellular phage titers recovered from all RVs remained comparable to their corresponding phage-only controls, indicating negligible adsorption-based depletion. Collectively, the results suggest that the impaired phage adsorption in the RVs could potentially reflect alteration of bacterial surface receptors or their accessibility.

### 3.4. Bacterial challenge assay

#### 3.4.1. 24 h Growth inhibition kinetics

PK_4 and PK_10 showed different patterns of growth inhibition during the 24-h bacterial (VP33) challenge. PK_4 showed substantial early growth suppression by keeping the bacterial turbidity close to baseline during the early hours of incubation, but this was followed by progressive regrowth after around 6 hours of incubation. In contrast, PK_10 produced relatively less pronounced early suppression as compared to PK_4, but maintained stronger inhibition during prolonged incubation. The cocktail demonstrated the most sustained growth inhibitory effect, maintaining low turbidity throughout the assay. At 24 h endpoint, PK_4, PK_10, and cocktail achieved approximately 0.57, 0.28, and 0.15 OD₆₀₀ values, respectively (Fig. 3A). Statistical analysis further confirmed the significant effect of treatment and incubation time, together with a significant treatment into time interaction, showing that both the magnitude and temporal pattern of the bacterial growth differed among treatments (P < 0.0001).

**Figure 3.**
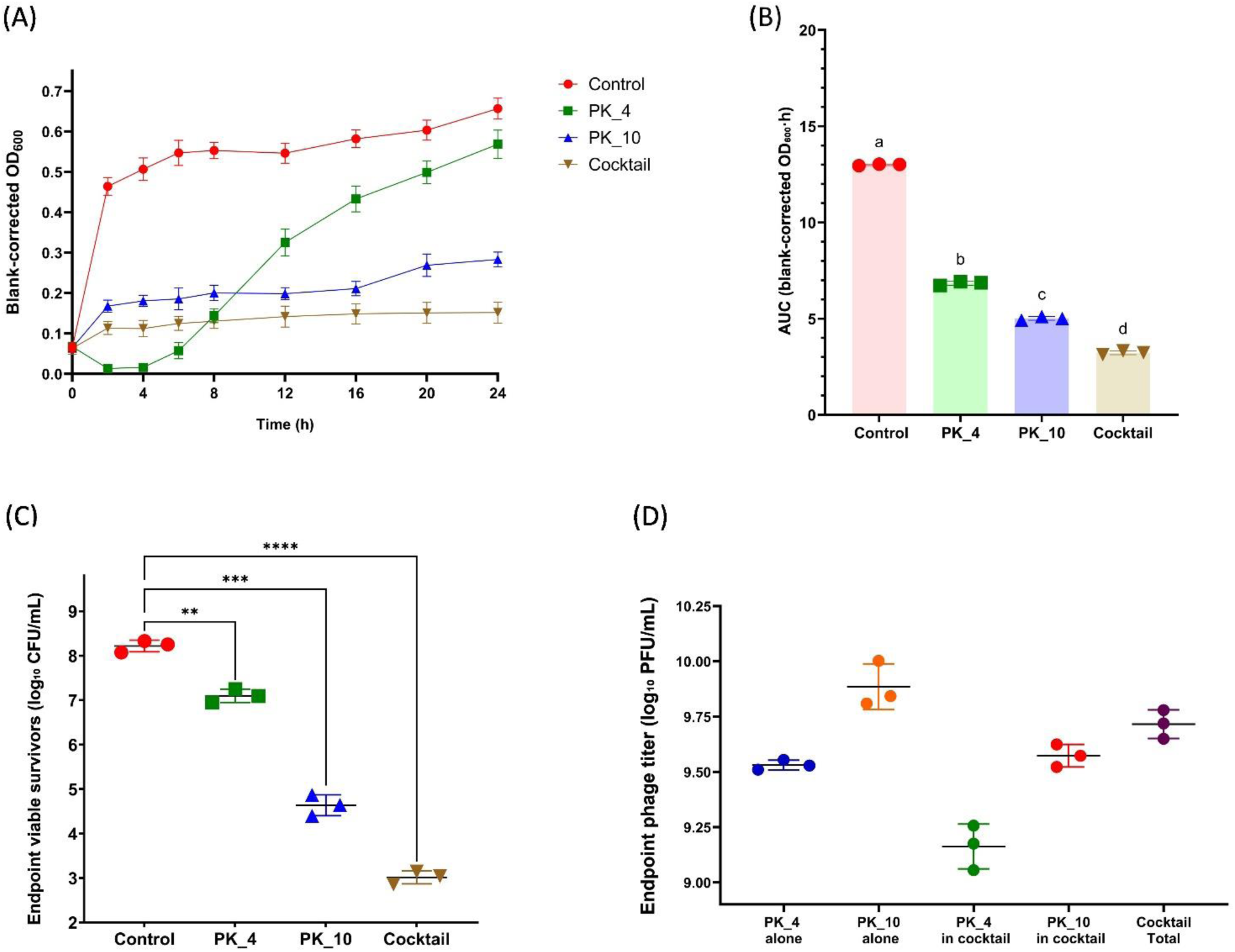
Growth inhibition and endpoint survival assay. (A) Blank-corrected OD₆₀₀ growth kinetics during the 24-h challenge. Values represent mean ± SD from three independent biological replicates; lines connect measured time points. Treatment, time, and their interaction were evaluated by two-way repeated-measures ANOVA. (B) Cumulative bacterial growth expressed as the area under the OD₆₀₀–time curve (AUC). Different lowercase letters indicate significant differences among treatments (one-way ANOVA followed by Tukey’s multiple-comparisons test, P < 0.05). (C) Viable bacterial populations recovered after 24 h, expressed as log₁₀ CFU/mL. Statistical comparisons with the untreated control are shown where applicable. (D) Endpoint infectious-phage concentrations expressed as log₁₀ PFU/mL. PK_4 and PK_10 were enumerated individually in single-phage and cocktail treatments, and total cocktail titers were calculated from the corresponding component titers. Values are presented as mean ±SD.

The results of the cumulative bacterial growth estimated by area under the curve (AUC) were found consistent with the growth inhibition kinetics. AUC reduction of 47%, 61%, and 75% was obtained following PK_4, PK_10, and cocktail treatments, respectively, relative to the untreated control (Fig. 3B). AUC differences were also significant among the treatments, with all pairwise comparisons remaining significant following multiple-comparison correction. Overall, the most sustained and pronounced suppression of the bacterial growth in 24 h bacterial challenge assay was achieved with the cocktail treatment, followed by PK_10 and PK_4.

#### 3.4.2. Endpoint bacterial survival and phage persistence

Endpoint viable counts differed markedly among treatments (Fig. 3C). The untreated control population reached approximately 1.7 × 10⁸ CFU/mL at 24 h endpoint. PK_4, PK_10 and cocktail treatments achieved the growth reductions of approximately 1.12, 3.58, and 5.21 log₁₀ CFU/mL, respectively, relative to the time matched untreated control. PK_10 and cocktail showed considerably better growth suppression potential as compared to PK_4. Overall, the cocktail demonstrated the best growth suppression potential at 24 h endpoint. Representative endpoint isolates recovered from the phage treated populations were all found resistant to the corresponding treatments, implicating resistance development as the main cause of bacterial rebound.

Higher titers of infectious phages were recovered after 24 h in all treatments (Fig. 3D). Endpoint titers reached approximately 3.40 × 10⁹ PFU/mL for PK_4 and 7.83 × 10⁹ PFU/mL for PK_10. In cocktail-treated cultures, PK_4 and PK_10 reached approximately 1.48 × 10⁹and 3.76 × 10⁹ PFU/mL, respectively, yielding a combined titer of approximately 5.24 × 10⁹ PFU/mL. Although both phages were recovered at substantial numbers, PK_10 consistently exhibited higher numerical endpoint titers than PK_4, both individually and within the cocktail.

Comparable growth inhibition profiles were observed against additional phage susceptible clinical *V. parahaemolyticus* isolates included in the host panel (Fig. 4), therefore, VP33, the original isolation host of PK_4 and PK_10 was used as representative strain for detailed analysis.

**Figure 4.**
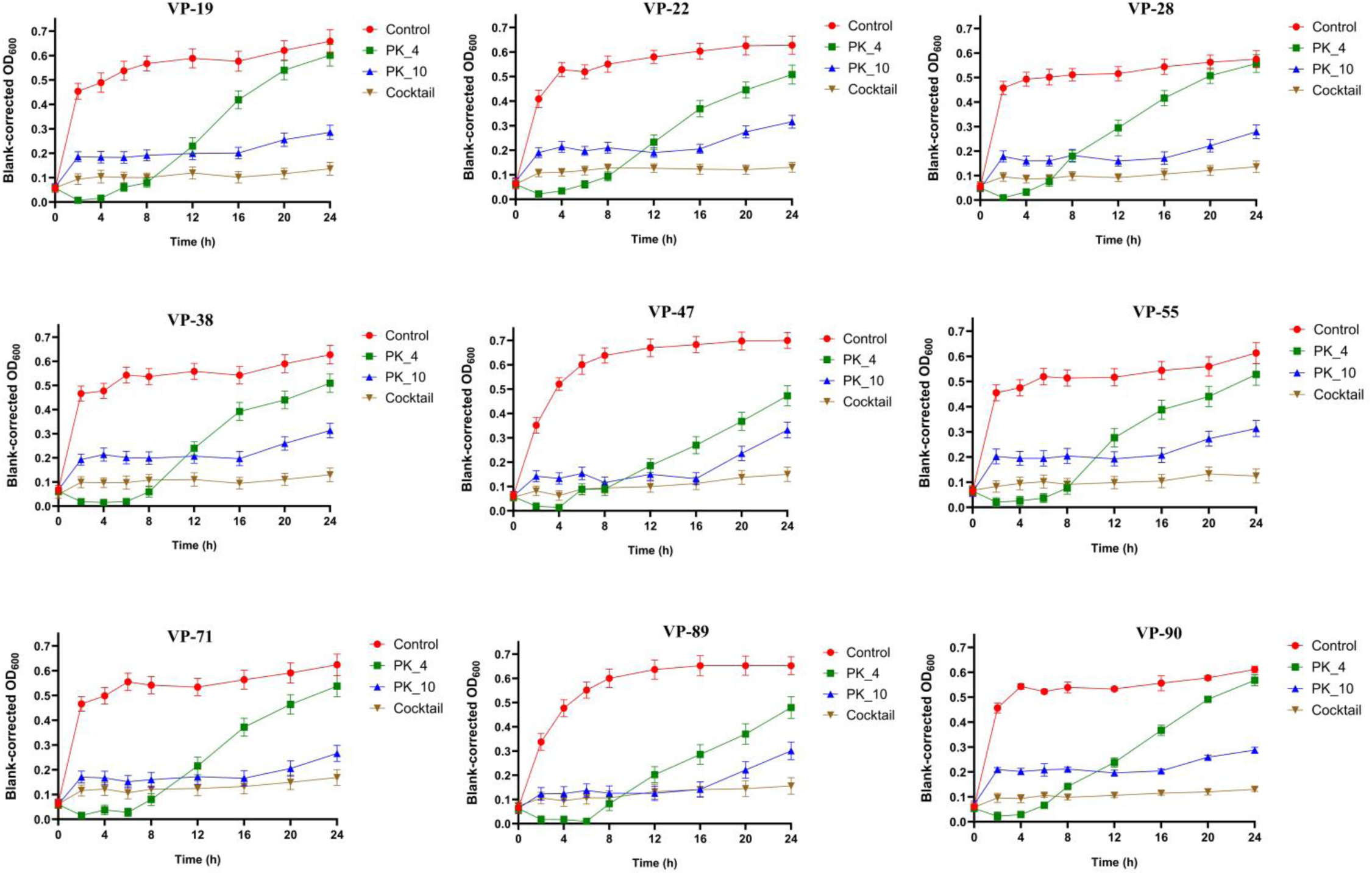
Growth-inhibition profiles of PK_4, PK_10, and their cocktail against additional *V. parahaemolyticus* clinical isolates. Growth of nine phage-susceptible isolates was monitored by OD₆₀₀ over 24 h in untreated controls and following phage treatments. Values represent mean ±SD from three independent experiments.

### 3.5. Phage Genomic Analysis

#### 3.5.1. Genomic characteristics and functional annotation of PK_4 and PK_10

PK_4 has a genome of 78,480-bp with GC content of 46.10%, whereas PK_10 possessed a genome of 43,220-bp with GC content of 43.26%. Both genomes showed complete read coverage and were classified by CheckV as complete, without any detectable contamination. Pharokka predicted 113 CDSs in the genome of PK_4 and 58 CDSs were predicted in PK_10 genome, corresponding to the coding densities of 95.13% and 96.74%, respectively. Complete CDS-level annotations for PK_4 and PK_10 are provided in supplementary materials Table S1 and Table S2, respectively.

An extensive DNA replication repertoire was encoded by PK_4 along with a clearly resolved structural module including the tail fiber, distal tail, tape-measure and additional tail-associated proteins. PK4_CDS_0051 was annotated as an endolysin, while its head and packaging region encoded a major head protein, portal protein and terminase large subunit. Similarly, PK_10 encoded DNA replication associated proteins including DNA primase, helicase, DNA polymerase and ATP-dependent DNA ligase. The structural region of PK_10 contained virion structural proteins, a tail protein, major head protein, head scaffolding protein, portal protein and terminase large subunit (Fig. 5). Neither genome contained detectable antimicrobial-resistance genes, virulence associated factors or identifiable integration/excision genes. BACPHLIP predicted predominantly virulent lifestyles for PK_4 and PK_10. The complete genome sequences of bacteriophages PK_4 and PK_10 were deposited in the NCBI GenBank database under accession numbers PX990982 and PX990983, respectively.

**Figure 5.**
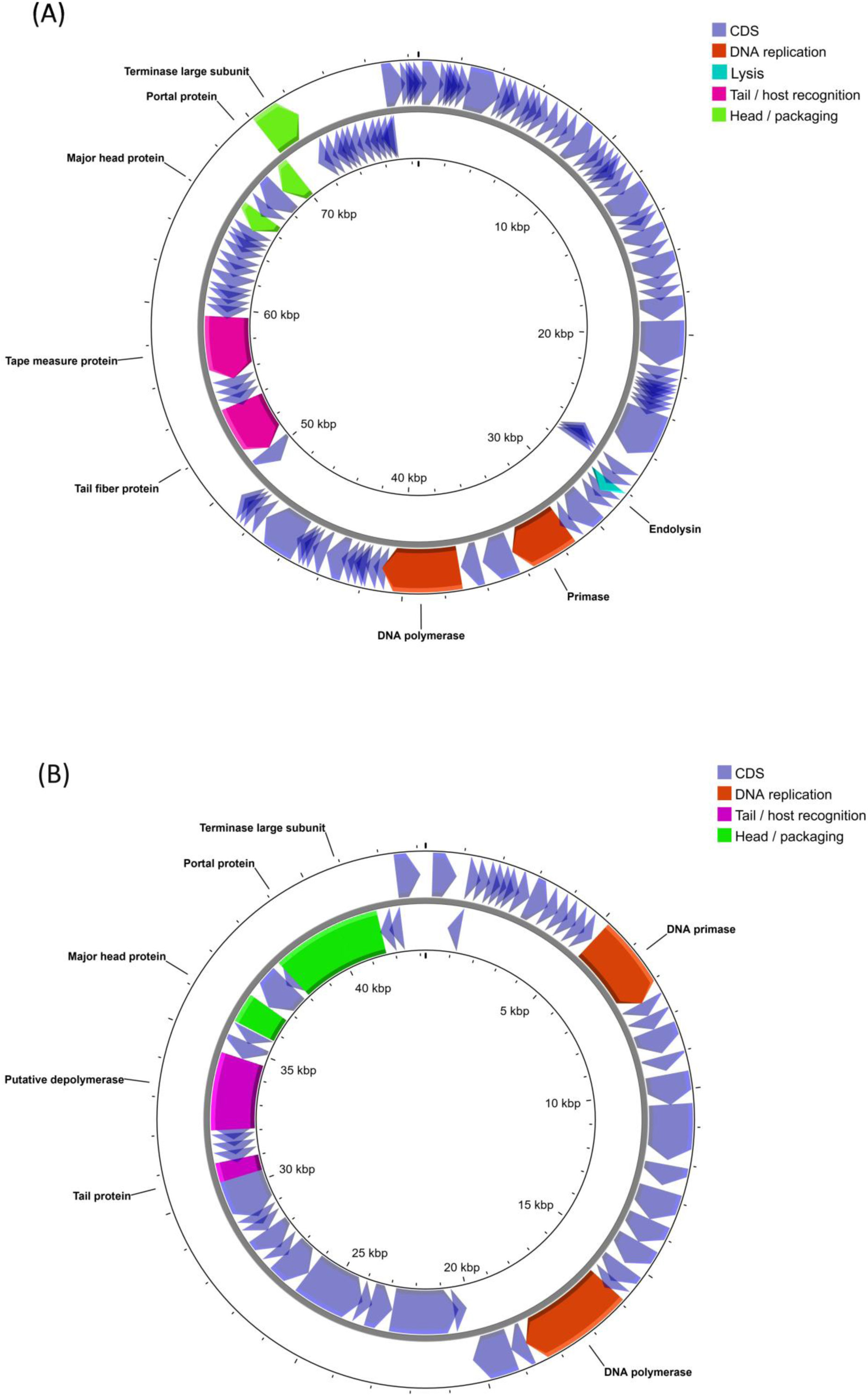
Circular genome maps of bacteriophages. Circular representations of the genomes of PK_4 (A) and PK_10 (B), showing the genomic organization and predicted coding sequences (CDSs). Arrows indicate CDS location and transcriptional orientation, and genomic coordinates are shown in kilobase pairs (kbp). Selected genes of structural and functional relevance are annotated.

#### 3.5.2. Putative depolymerase of PK_10

PK_10 produced plaques with expanding halos, suggesting polysaccharide degrading activity. PK10_CDS_0048 was located within the virion structural region and encoded an 848 amino acid protein showing similarity to tail associated proteins of related Vibrio phages. Subsequent structural homology analysis indicated similarity to β-helical carbohydrate-active proteins. Together with its genomic location and halo-plaque phenotype, these findings support the annotation of PK10_CDS_0048 as putative tail-associated polysaccharide depolymerase.

#### 3.5.3. Comparative Phage genomics and taxonomic analysis

Intergenomic analysis of PK_4, PK_10, and 34 previously reported *V. parahaemolyticus* phages revealed a contrasting genomic placement for PK_4 and PK_10. PK_4 clustered closely with SHOU24 and vB_VpaS_1601, sharing 97.21% and 99.79% intergenomic similarity, respectively, and was placed within the same species level genomic cluster by VIRIDIC. In contrast, PK_10 showed the maximum similarity of only 1.04% approximately to the other *V. parahaemolyticus* phages in the dataset, and therefore characterized as a genus level singleton within this dataset (Fig. 6).

**Figure 6.**
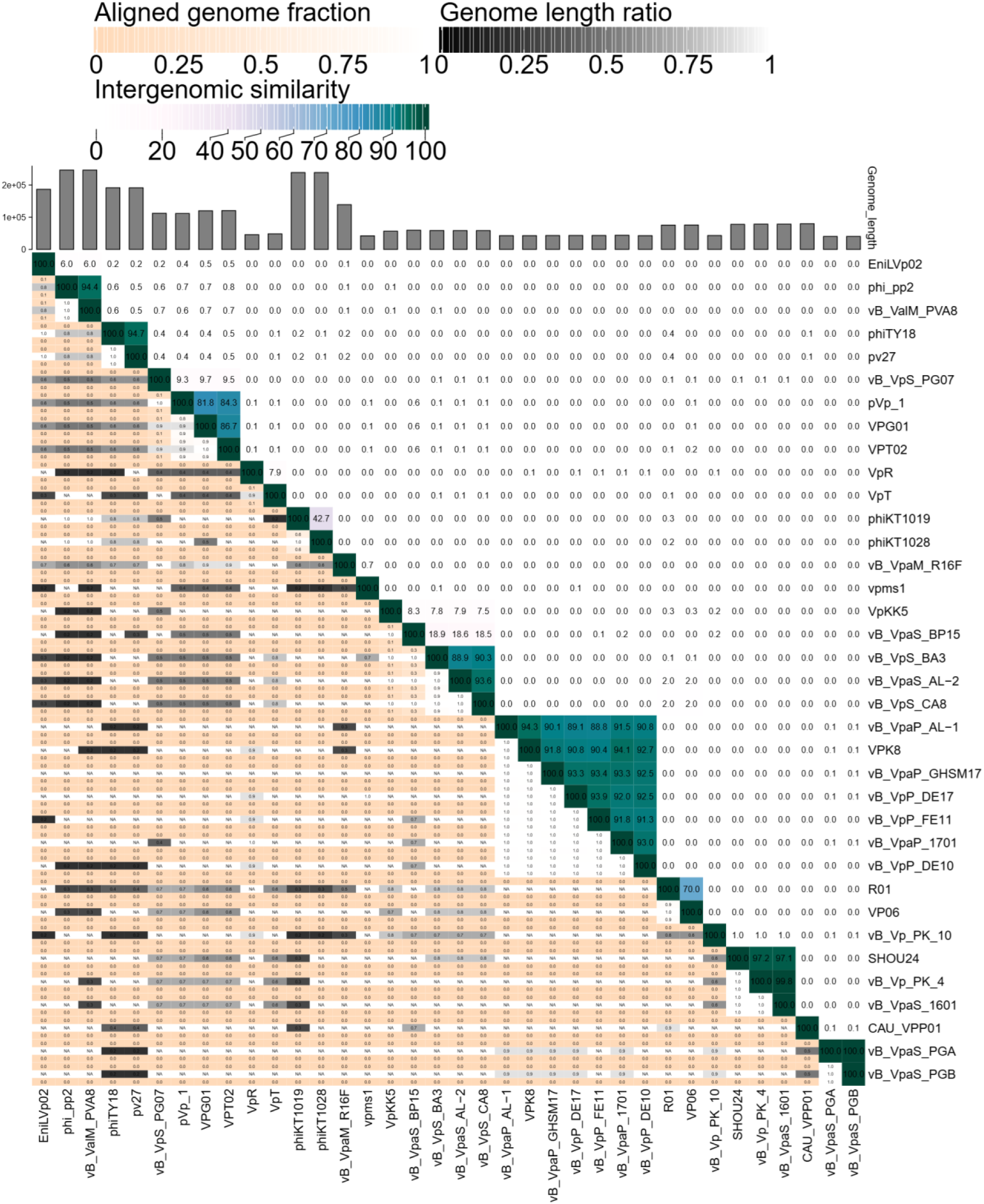
Pairwise intergenomic similarity heatmap of 36 *Vibrio parahaemolyticus* phages generated using VIRIDIC. The heatmap presents all-against-all intergenomic similarities among the analyzed phage genomes, with darker green shading indicating higher similarity. The upper bar plot denotes genome length, while the side annotations show aligned genome fraction and genome length ratio.

These contrasting relationships were further confirmed by a broader database-guided comparison. PK_4 remined closely related to SHOU24 and vB_VpaS_1601, while the closest genome identified to PK_10 was PVA7, sharing only 58.80% VIRIDIC intergenomic similarity. Other reference genomes showed still lower similarities to PK_10, and none reached the genus level threshold of 70% similarity. Together with the absence of an established lower rank match, these findings support PK_10 as a candidate novel genus-level lineage, pending formal taxonomic classification.

### 3.6. Host range of PK_4 and PK_10

PK_4 and PK_10, both showed almost identical host susceptibility profiles. 18 isolates (75%), out of 24 clinical *V. parahaemolyticus* isolates tested, were susceptible to both the phages, whereas the remaining 6 isolates (25%) were resistant to both. Both phages showed moderate to high EOP values among the susceptible isolates, confirming productive infection across the permissive host range. Neither phage showed any activity against the additional reference strains (Table 1). Later, the genome-based characterization in section (3.7.1) showed that all phage susceptible 18 isolates belong to ST3 O3:K6 lineage, whereas all resistant isolates fall in ST groups other than the ST3 (Fig. 7).

**Figure 7.**
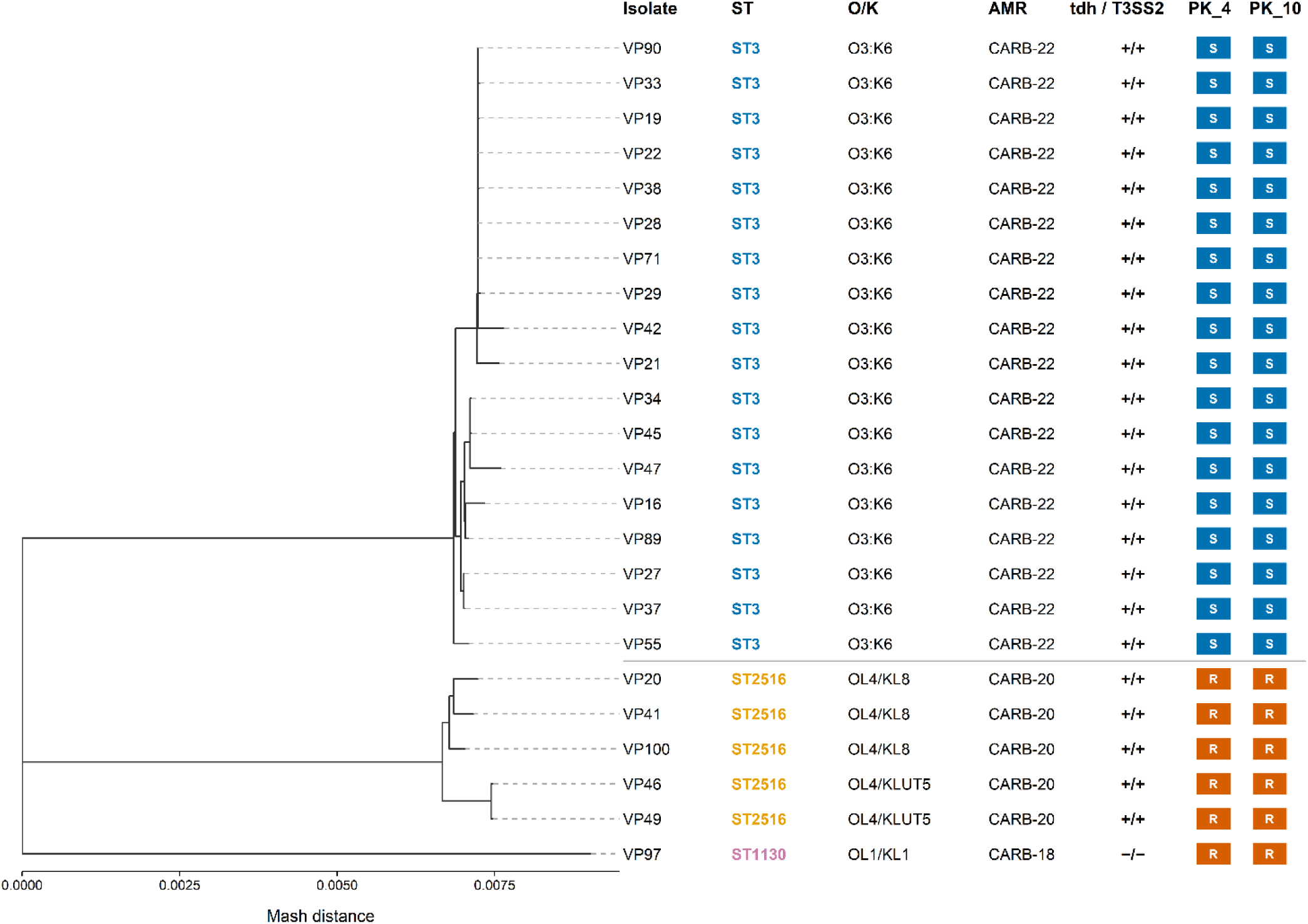
Genome-resolved host range of bacteriophages PK_4 and PK_10 across 24 *Vibrio parahaemolyticus* isolates. Genome-wide relatedness was inferred from Mash distances and visualized with Mashtree. S, susceptible; R, resistant; +/+, tdh and T3SS2 detected; −/−, neither detected. Branch lengths represent Mash genome distances.

### 3.7. Whole genome sequencing analysis of bacterial Host panel

#### 3.7.1. Genome resolved host range analysis

All 24 isolates generated good quality genomes for comparative analysis. MLST analysis resolved the host panel into three sequence types including ST3 (18/24), ST2516 (5/24), and ST1130 (1/24). Whole genome mash distance analysis grouped ST3 isolates as a closely related genomic cluster, distinct from ST2516 and ST1130 isolates (Fig. 7). All 18 ST3 isolates were found susceptible to both phages (PK_4 and PK_10), whereas all six non-ST3 isolates were resistant to both phages. The association between phage susceptibility and ST3 background was highly significant (Fisher’s exact test, *P* = 7.43 × 10⁻⁶). Kaptive assigned all ST3 genomes as OL3-or-OL13/KL6, and slide agglutination further classified these isolates as O3:K6. The ST2516 isolates carried OL4/KL8 or OL4/KLUT5, whereas VP97 (ST1130) was OL1/KL1.

Antimicrobial resistance genes and virulence profiles largely followed bacterial lineage rather than phage susceptibility. *tet(35)* was detected in all of the 24 *V. parahaemolyticus* isolates, while CARB-family β-lactamase alleles differed among sequence types. Both susceptible ST3 and resistant ST2516 isolates carried *tdh* and T3SS2-associated genes and lacked *trh,* indicating that these major virulence determinants did not explain the observed host-range pattern (Fig. 7).

### 3.8. Genomic analysis of phage-resistant variants

#### 3.8.1. Comparative genomics of resistant variants

Comparative genomic analysis of nine independently selected resistant variants of PK_4, PK_10, and cocktail treatments, three against each treatment, identified recurrent genetic variation within the broader genetic locus (28.6-kb) involved in capsular polysaccharide (KL6) biosynthesis and export on chromosome 1 (216,988– 245,600 bp). PK_4-selected resistance predominantly affected *yjbH,* a gene associated with extracellular surface-polysaccharide biogenesis. Specifically, P4_1 and P4_2 carried independent frameshift mutations in *yjbH*, comprising a 1-bp deletion and a 2-bp insertion, respectively. In contrast, P4_3 contained a 45-bp in-frame deletion in OCPCFJ_00214, encoding a 72-amino-acid hypothetical protein of unknown function within the KL6-associated locus. PK_10-selected variants exhibited a distinct mutational pattern involving genes associated with nucleotide-sugar metabolism. P10_2 carried a p.Ser164Pro substitution in *rfbB* (OCPCFJ_00218), annotated as encoding dTDP-glucose 4,6-dehydratase. In contrast, P10_1 and P10_3 harboured independent disruptive mutations in OCPCFJ_00231, annotated as *flaA1* and predicted to encode a UDP-N-acetylglucosamine dehydratase-family protein. These mutations included a premature termination codon (p.Arg451Ter) in P10_1 and a 1-bp insertion causing a frameshift in P10_3 (Fig. 8).

**Figure 8.**
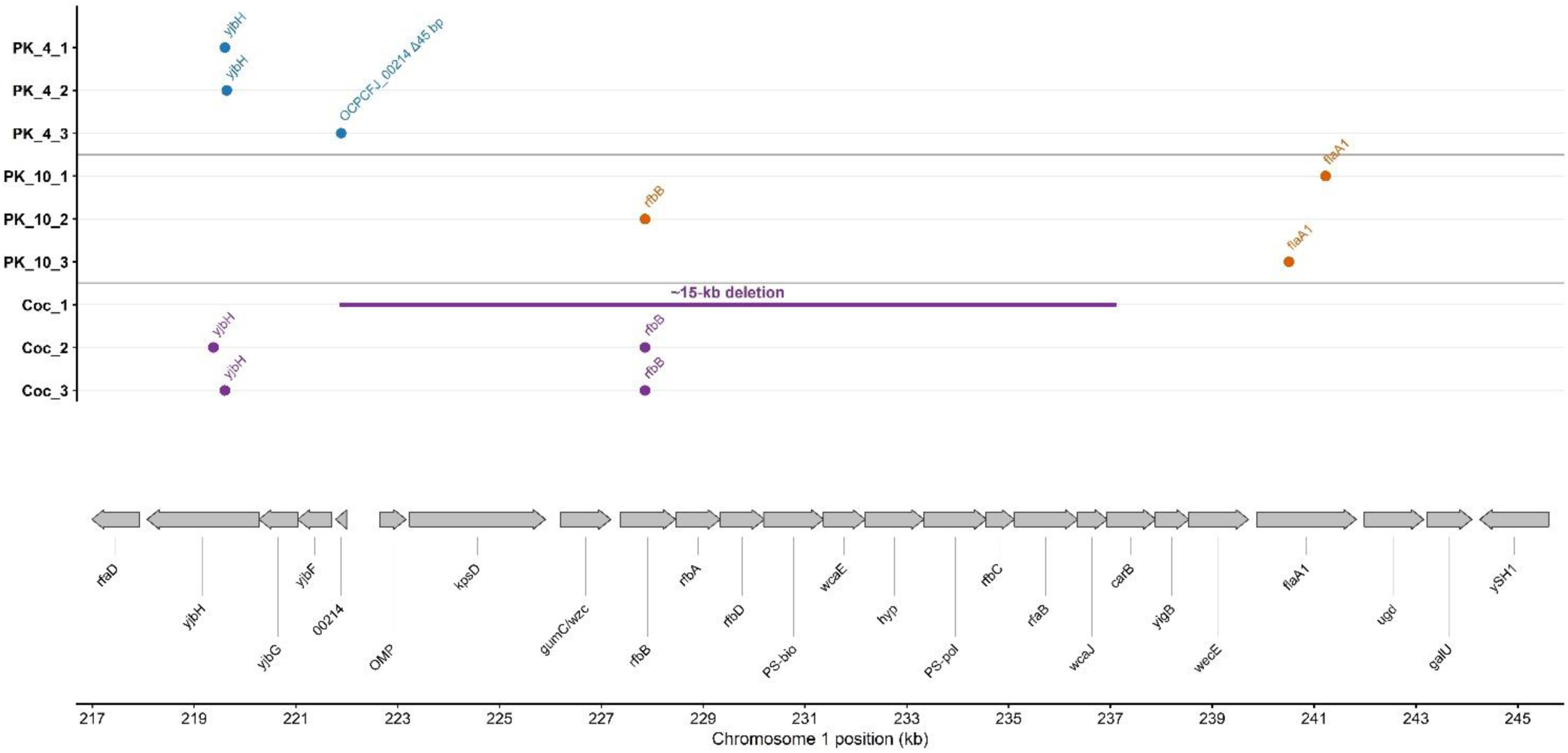
Resistance-associated mutations in the VP33 KL6-associated region. Mutations identified in nine independently selected resistant variants are mapped to the VP33 KL6-associated region on chromosome 1 (216,988–245,600 bp). Colors indicate selection treatment, and gene arrows indicate CDS orientation.

Cocktail-selected resistant variants exhibited further convergence on genes associated with the same surface-polysaccharide biosynthesis region. Cocktail_2 and Cocktail_3 carried mutations affecting both *yjbH* and *rfbB,* including the recurrent rfbB p.Ser164Pro substitution also identified in P10_2. In contrast, Cocktail_1 harboured a large deletion of approximately 15 kb spanning multiple genes associated with polysaccharide biosynthesis and export (Fig. 8). Interestingly, despite the involvement of the same broader genetic locus in escape mutants of PK_4 and PK_10, resistance to one phage didn’t confer cross resistance to the other, as all resistant variants to PK_4 remained susceptible to PK_10 and vice versa. Collectively, these findings suggest that the susceptibility of both phages could potentially be associated with the same broader surface polysaccharide system, with non-identical requirements for surface recognition, receptor accessibility, or associated polysaccharide structures.

#### 3.8.2. Difference in the query coverage across KL6-associated genetic locus

As the experimentally evolved resistance repeatedly affected the KL6 associated genetic locus, this locus was subsequently compared across 24 clinical *V. parahaemolyticus* isolates of the host panel. All 18 ST3/O3 isolates nearly showed full homologous coverage of the 28.6-kb VP33 KL6-associated sequence. In contrast, mean aggregate query coverage was found substantially lower among resistant non-ST3 isolates, averaging approximately 54.6% in ST2516/OL4-KL8, 45.4% in ST2516/OL4-KLUT5, and 53.8% in ST1130/OL1-KL1 isolates. These percentages reflect the proportion of the VP33 KL6 reference sequence with detectable homologous regions in each assembly and should not be interpreted as intact but truncated KL6 loci in the non ST3 population.

Gene level analysis of 25 CDSs within this 28.6-kb VP33 KL6 genomic locus provide even greater resolution (Fig. 9). The 18 ST3/O3 isolates demonstrated nearly complete query coverage across all 25 CDSs, whereas non ST3 isolates displayed a mosaic pattern with relatively conserved flanking genes and a central region containing multiple polysaccharide-biosynthesis genes showing limited or no detectable homology to VP33. Thus, the non-ST3 genomes could contain potentially absent or replaced VP33 KL6-associated genes or full length homologous with substantial sequence divergence (Fig. 9)

**Figure 9.**
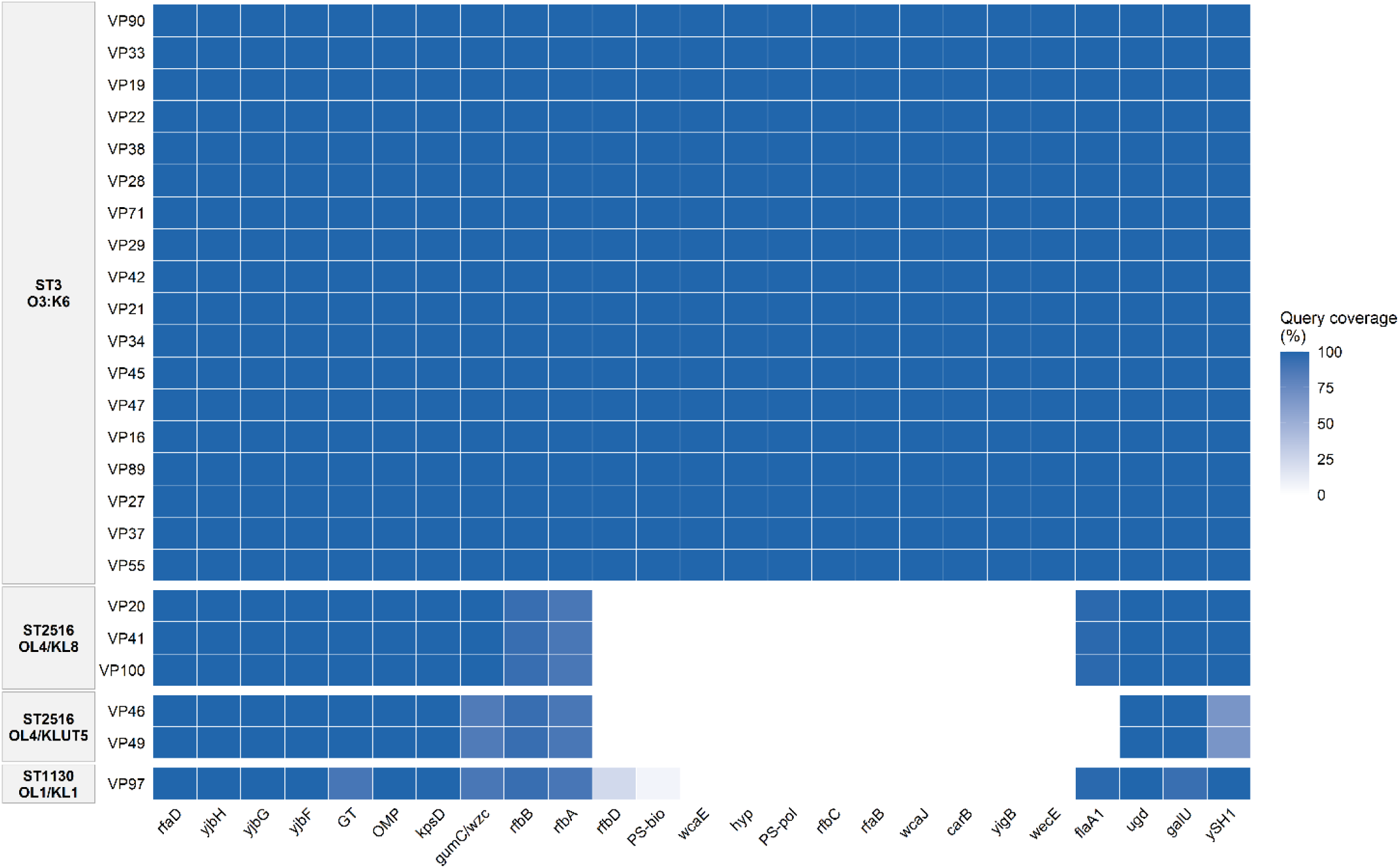
VP33 KL6-region CDS query coverage across 24 *V. parahaemolyticus* isolates. Each of the 25 VP33 KL6-associated CDSs was queried by BLASTn against each isolate assembly, with heat-map color representing query coverage from 0 to 100%.

## 4. Discussion

Narrow host range and rapid emergence of phage resistance are the two most important challenges of phage therapy, limiting treatment coverage and durability (Hatfull et al., 2022; Kim et al., 2024; Oromí-Bosch et al., 2023). Interaction between phage receptor binding proteins and cell surface structures strongly influence phage host specificity. Among the frequently observed routes to phage resistance is the alteration, loss, masking, or reduced expression of surface receptors (Gordillo Altamirano & Barr, 2021; Oromí-Bosch et al., 2023). Surface determinants that vary substantially among the bacterial strains and contribute to phage specificity are the lipopolysaccharides, outer membrane proteins, capsular polysaccharides, flagella, and pili. Similarly, in *Vibrio parahaemolyticus*, numerous O and K antigen loci have been described (Van Der Graaf-van Bloois et al., 2023).

Understanding of these limitations has increased interest in receptor informed phage selection. Recent studies are focusing on the use of host-factor mapping, resistance profiles, and receptor “complementarity groups” to select effective phage candidate for cocktail development (Bertozzi Silva et al., 2016; Kim et al., 2024; Rotman et al., 2024). Extending such approaches to food and aquaculture biocontrol could provide a more rational basis for selecting complementary phages than host range breadth alone (Gordillo Altamirano & Barr, 2021).

In the present study, two lytic phages PK_4 and PK_10 and their cocktail has been characterized against a panel of 24 clinical *V. parahaemolyticus* isolates. Both phages demonstrated pronounced antimicrobial activity against all tested ST3/O3 isolates carrying KL6, whereas the isolates with alternative O/K backgrounds were resistant. The pandemic O3:K6 lineage has achieved extensive global dissemination and remains epidemiologically important in Asia (Han et al., 2016; Muzembo et al., 2024; Nair et al., 2007). In China, although O10 became dominant nationally in 2021–2022, O3 remained the predominant serotype over the entire 2013–2022 surveillance duration and was still the most prevalent serotype in the Pearl River Delta during 2022–2023 (Jiang et al., 2024; Wang et al., 2025).

The genomic evidence gathered in this study indicates towards a surface polysaccharide-based mechanism of host phage initial interaction as resistance associated mutations selected by both the phages and their cocktail were localized within the KL6 associated genetic locus (Table 2; Fig. 8). This interpretation has been backed by a recent study which experimentally demonstrate O3’s “capsular polysaccharide” antigen as essential receptor for phage VP882 (Sargen & Bassler, 2026). Another study identified capsular polysaccharide as the primary adsorption receptor of phage vB_VpM-PP270 on the basis of phage resistance arising through mutations in CPS biosynthesis genes (Xihui et al., 2025). Together, these observations support the potential involvement of the broader KL6-associated surface-polysaccharide system in PK_4 and PK_10 susceptibility, which require further experimental evaluation as discussed in the limitation section 5 below.

**Table 2.**
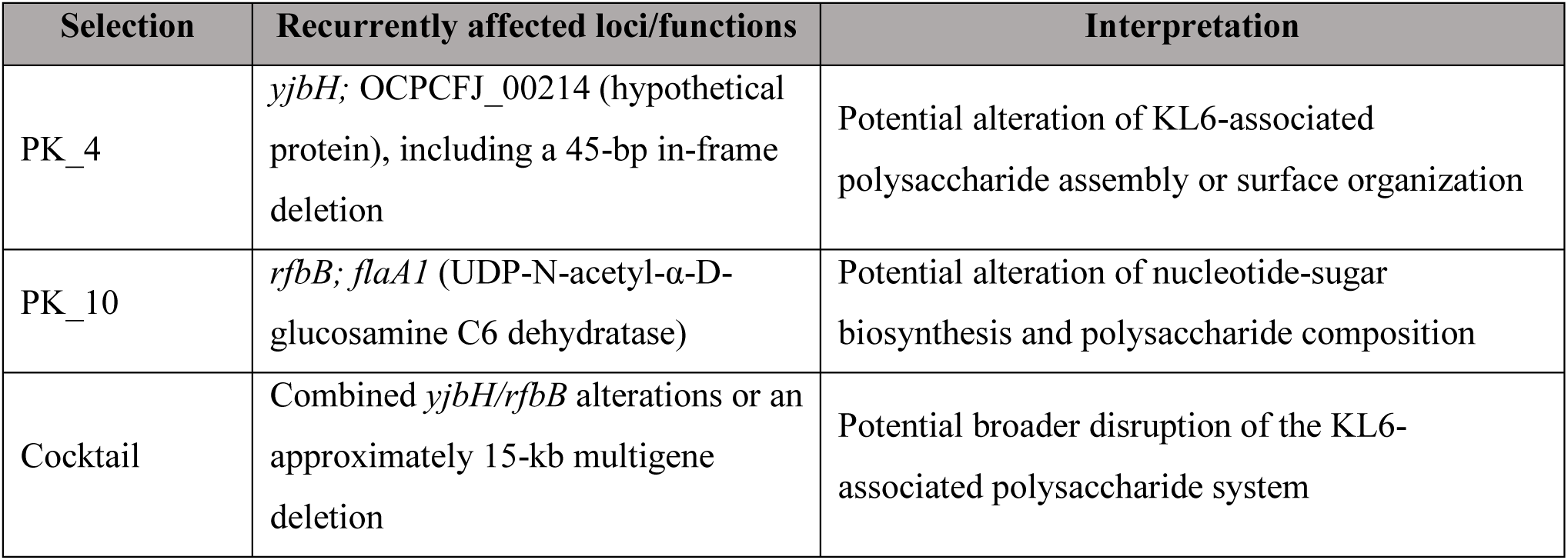
Major resistance-associated alterations selected by PK_4, PK_10, and their cocktail.

| **Selection** | **Recurrently affected loci/functions** | **Interpretation** |
|---|---|---|
| PK_4 | *yjbH;* OCPCFJ_00214 (hypothetical protein), including a 45-bp in-frame deletion | Potential alteration of KL6-associated polysaccharide assembly or surface organization |
| PK_10 | *rfbB; flaA1* (UDP-N-acetyl-α-D-glucosamine C6 dehydratase) | Potential alteration of nucleotide-sugar biosynthesis and polysaccharide composition |
| Cocktail | Combined *yjbH/rfbB* alterations or an approximately 15-kb multigene deletion | Potential broader disruption of the KL6-associated polysaccharide system |

In contrast to the serotype specific susceptibility observed in our study, some of the previous reports have also shown that phage host susceptibility is not strictly determined by serotype. Phage FE11 lysed *V. parahaemolyticus* isolates belonging to multiple serotypes, similarly phage vB_VpaP_DE10 demonstrated activity across several O groups, with variable susceptibility even among isolates sharing the same O type (Yang et al., 2022; Ye et al., 2022). These differences could arise due to the innate variations in phage receptor specificity or the involvement of some additional bacterial factors that could influence productive infection (De Jonge et al., 2019; Leprince et al., 2026).

Interestingly, the cocktail selected resistant variants either combine alterations involving *yjbH* and *rfbB, or a* large deletion of approximately 15-kb within the KL6 genetic locus, suggesting higher genetic barrier to simultaneously escape PK_4 and PK_10. These findings are consistent with the results obtained from 24-h growth-inhibition experiment, in which cocktail restricted the endpoint viable population by approximately 5.21 log₁₀ CFU/mL relative to the untreated control, achieving substantially grater reduction as compared with the reduction achieved following single phage treatments. Similar advantages of receptor-informed or complementary phage combinations have been reported in other bacterial pathogens (Fujiki et al., 2026; Kim et al., 2024; Rotman et al., 2024).

An interesting feature of PK_4 and PK_10 combination is that both phages exhibited largely an overlapping activity against the same host panel, yet imposing potentially non-identical route to resistance. All resistant variants to PK_4 remained susceptible to PK_10 and vise versa, which indicates that the escape from one phage does not automatically confer cross resistance to the other. This finding highlights an important distinction in cocktail design: breadth of host range coverage and resistance suppression are separate but complementary objectives. A cocktail may combine phages that could infect different strains within a population and hence may broaden the spectrum of population coverage, whereas combining multiple phages active against a same set of strains or a specific lineage but use non-redundant infection pathways may provide greater protection against escape within that targeted population. The latter principle propagating the receptor-complementarity approaches has been discussed in some recent studies against other bacterial pathogens (Fujiki et al., 2026; Kim et al., 2024).

The broader significance of these findings lies in demonstrating that phages with overlapping host ranges can provide complementary protection against bacterial resistance. By integrating host-range profiling, resistance phenotyping, adsorption kinetics, and comparative genomics, this study provides evidence that PK_4 and PK_10 impose non-identical constraints on bacterial escape within a clinically relevant *V. parahaemolyticus* population. Their enhanced efficacy in combination, together with the demonstrated antibacterial activity in liquid cultures, further supports their potential for targeted seafood biocontrol. Importantly, these findings suggest that rational phage cocktail design should consider not only the breadth of susceptible bacterial populations but also the diversity of resistance pathways targeted within those populations. Incorporating resistance profiling and genomic characterization into phage selection could therefore improve the identification of complementary candidates for developing more effective and durable phage cocktails.

The present findings also provide several opportunities for further investigation. Although the host panel included genetically distinct *V. parahaemolyticus* lineages, future studies involving larger, geographically diverse collections of O3:K6 and other O/K backgrounds, including aquaculture-associated and AHPND-associated isolates, would help establish the broader applicability of these phages and clarify the relationship between bacterial surface diversity and susceptibility.

Additional evaluations under application-relevant conditions, including food-contact surfaces, seafood-processing environments, and aquaculture systems, would further support their practical development. Moreover, the expanding halo phenotype of PK_10 suggests potential polysaccharide-degrading activity, warranting structural and functional characterization of its putative depolymerase, particularly against extracellular polysaccharides and bacterial biofilms.

Finally, although the combined genomic and adsorption evidence implicates the KL6-associated surface-polysaccharide system in phage susceptibility, the precise receptor requirements of PK_4 and PK_10 remain to be established. Targeted gene disruption and complementation, together with purified CPS/LPS competition and complementary binding assays, would provide further mechanistic resolution. Such investigations are being pursued to extend the present findings and inform receptor-guided phage cocktail development.

## 5. Conclusion

PK_4 and PK_10 exhibited distinct biological characteristics and strong lytic activity against clinical ST3/O3:K6 *V. parahaemolyticus* isolates. Their combination achieved more sustained bacterial suppression and markedly reduced the recovery of resistant survivors compared with either phage alone. Genomic analysis of phage-resistant variants implicated the KL6-associated surface-polysaccharide region in phage susceptibility, while reciprocal cross-susceptibility suggested non-identical routes to resistance. The demonstrated antibacterial activity of PK_4, PK_10 highlights their potential as biocontrol agents against *V. parahaemolyticus*. Further receptor-validation studies are warranted to elucidate the molecular mechanisms underlying phage recognition and resistance.

## Supporting information

Supplementary Table S1. Complete CDS annotation of bacteriophage PK_4

Supplementary Table S2. Complete CDS annotation of bacteriophage PK_10

## CRediT authorship contribution statement

**Muhammad Janees Imdad**: Conceptualization, Methodology, Investigation, Data curation, Formal analysis, Visualization, Writing – original draft. **Hafsa Khalid**: Investigation, Methodology, Data curation, Validation. **Huan Li**: Software, Formal analysis, Visualization. **Lei Zhu**: Methodology, and Validation. **Yong Zhao**: Resources, Funding acquisition. **Zhaohuan Zhang**: Supervision, Resources, Funding acquisition. **Pradeep Kumar Malakar**: Conceptualization, Supervision, Project administration, Funding acquisition, Writing – review & editing.

## Data availability

The complete genome sequences of bacteriophages PK_4 and PK_10 have been deposited in the NCBI GenBank database under accession numbers PX990982 and PX990983, respectively. The corresponding raw sequencing reads have been deposited in the NCBI Sequence Read Archive (SRA) under BioProject accession number PRJNA1417137. At the time of preprint submission, these records are under scheduled release holds. Public release of the genome sequences and raw sequencing data will be requested following the posting of this preprint. Additional supporting data are provided within the manuscript and its accompanying supplementary materials.

## Acknowledgements

The authors gratefully acknowledge the staff of the International Research Center for Food and Health, Shanghai Ocean University, for their support and assistance throughout this study.

## References

Abedon, S. T., Danis-Wlodarczyk, K. M., & Wozniak, D. J. (2021). Phage Cocktail Development for Bacteriophage Therapy: Toward Improving Spectrum of Activity Breadth and Depth. Pharmaceuticals, 14(10), 1019. 10.3390/ph14101019

Ackermann, H.-W. (2009). Basic Phage Electron Microscopy. In M. R. J. Clokie & A. M. Kropinski (Eds.), Bacteriophages (Vol. 501, pp. 113–126). Humana Press. 10.1007/978-1-60327-164-6_12

Ahmadi, M., Esrafili, A., Pazoki-Toroudi, H., Gorjipour, F., & Rezaei Kalantary, R. (2025). Occurrence, environmental correlates, and risk assessment of Vibrio parahaemolyticus in Caspian sea coastal waters. Scientific Reports, 16(1), 153. 10.1038/s41598-025-28883-w

Alcock, B. P., Huynh, W., Chalil, R., Smith, K. W., Raphenya, A. R., Wlodarski, M. A., Edalatmand, A., Petkau, A., Syed, S. A., Tsang, K. K., Baker, S. J. C., Dave, M., McCarthy, M. C., Mukiri, K. M., Nasir, J. A., Golbon, B., Imtiaz, H., Jiang, X., Kaur, K., … McArthur, A. G. (2023). CARD 2023: Expanded curation, support for machine learning, and resistome prediction at the Comprehensive Antibiotic Resistance Database. Nucleic Acids Research, 51(D1), D690–D699. 10.1093/nar/gkac920

Algammal, A. M., Alghamdi, S., Almessiry, B. K., Kabrah, A., Sindi, A. S., Alshahrani, M. Y., Al-Olayan, E., Youssef, F. M., Abdelsamea, S. S., Dayrit, G. B., & Mabrok, M. (2025). In-depth characterization of virulence traits, pathogenicity, antibiogram, and antibiotic resistance genes of MDR Vibrio parahaemolyticus retrieved from shrimp. Scientific Reports, 15(1), 34285. 10.1038/s41598-025-20333-x

Bankevich, A., Nurk, S., Antipov, D., Gurevich, A. A., Dvorkin, M., Kulikov, A. S., Lesin, V. M., Nikolenko, S. I., Pham, S., Prjibelski, A. D., Pyshkin, A. V., Sirotkin, A. V., Vyahhi, N., Tesler, G., Alekseyev, M. A., & Pevzner, P. A. (2012). SPAdes: A New Genome Assembly Algorithm and Its Applications to Single-Cell Sequencing. Journal of Computational Biology, 19(5), 455–477. 10.1089/cmb.2012.0021

Bej AK, Patterson DP, Brasher CW, Vickery MC, Jones DD, Kaysner CA. (1999). Detection of total and hemolysin-producing Vibrio parahaemolyticus in shellfish using multiplex PCR amplification of tl, tdh and trh. J Microbiol Methods, 36(3):215–25. doi: 10.1016/s0167-7012(99)00037-8

Bertozzi Silva, J., Storms, Z., & Sauvageau, D. (2016). Host receptors for bacteriophage adsorption. FEMS Microbiology Letters, 363(4), fnw002. 10.1093/femsle/fnw002

Bouras, G., Nepal, R., Houtak, G., Psaltis, A. J., Wormald, P.-J., & Vreugde, S. (2023). Pharokka: A fast scalable bacteriophage annotation tool. Bioinformatics, 39(1), btac776. 10.1093/bioinformatics/btac776

Camacho, C., Coulouris, G., Avagyan, V., Ma, N., Papadopoulos, J., Bealer, K., & Madden, T. L. (2009). BLAST+: Architecture and applications. BMC Bioinformatics, 10(1), 421. 10.1186/1471-2105-10-421

Campbell, A. M., Gavilan, R. G., Abanto Marin, M., Yang, C., Hauton, C., Van Aerle, R., & Martinez-Urtaza, J. (2024). Evolutionary dynamics of the successful expansion of pandemic Vibrio parahaemolyticus ST3 in Latin America. Nature Communications, 15(1), 7828. 10.1038/s41467-024-52159-y

Chapman, W. M., Lieske, D. J., Richards, C., Clements, J. C., & Kurek, J. (2026). Rapidly Warming Waters Drive *VIBRIO PARAHAEMOLYTICUS* Abundance in a Northern Gulf. Global Change Biology Communications, 1(2), e70024. 10.1002/gcb4.70024

Chen, L., Wang, J., Chen, J., Zhang, R., Zhang, H., Qi, X., & He, Y. (2023). Epidemiological characteristics of Vibrio parahaemolyticus outbreaks, Zhejiang, China, 2010–2022. Frontiers in Microbiology, 14, 1171350. 10.3389/fmicb.2023.1171350

Chen, S., Zhou, Y., Chen, Y., & Gu, J. (2018). fastp: An ultra-fast all-in-one FASTQ preprocessor. Bioinformatics, 34(17), i884–i890. 10.1093/bioinformatics/bty560

Chklovski, A., Parks, D. H., Woodcroft, B. J., & Tyson, G. W. (2023). CheckM2: A rapid, scalable and accurate tool for assessing microbial genome quality using machine learning. Nature Methods, 20(8), 1203–1212. 10.1038/s41592-023-01940-w

Danecek, P., Bonfield, J. K., Liddle, J., Marshall, J., Ohan, V., Pollard, M. O., Whitwham, A., Keane, T., McCarthy, S. A., Davies, R. M., & Li, H. (2021). Twelve years of SAMtools and BCFtools. GigaScience, 10(2), giab008. 10.1093/gigascience/giab008

De Jonge, P. A., Nobrega, F. L., Brouns, S. J. J., & Dutilh, B. E. (2019). Molecular and Evolutionary Determinants of Bacteriophage Host Range. Trends in Microbiology, 27(1), 51–63. 10.1016/j.tim.2018.08.006

Elmahdi, S., DaSilva, L. V., & Parveen, S. (2016). Antibiotic resistance of Vibrio parahaemolyticus and Vibrio vulnificus in various countries: A review. Food Microbiology, 57, 128–134. 10.1016/j.fm.2016.02.008

Ewels, P., Magnusson, M., Lundin, S., & Käller, M. (2016). MultiQC: Summarize analysis results for multiple tools and samples in a single report. Bioinformatics, 32(19), 3047–3048. 10.1093/bioinformatics/btw354

Feldgarden, M., Brover, V., Gonzalez-Escalona, N., Frye, J. G., Haendiges, J., Haft, D. H., Hoffmann, M., Pettengill, J. B., Prasad, A. B., Tillman, G. E., Tyson, G. H., & Klimke, W. (2021). AMRFinderPlus and the Reference Gene Catalog facilitate examination of the genomic links among antimicrobial resistance, stress response, and virulence. Scientific Reports, 11(1), 12728. 10.1038/s41598-021-91456-0

Fleischmann, S., Herrig, I., Wesp, J., Stiedl, J., Reifferscheid, G., Strauch, E., Alter, T., & Brennholt, N. (2022). Prevalence and Distribution of Potentially Human Pathogenic Vibrio spp. On German North and Baltic Sea Coasts. Frontiers in Cellular and Infection Microbiology, 12, 846819. 10.3389/fcimb.2022.846819

Fu, S., Wang, Q., Wang, R., Zhang, Y., Lan, R., He, F., & Yang, Q. (2022). Horizontal transfer of antibiotic resistance genes within the bacterial communities in aquacultural environment. Science of The Total Environment, 820, 153286. 10.1016/j.scitotenv.2022.153286

Fujiki, J., Tamamura, K., Nakamura, K., Nakamura, T., Sakata, Y., Kimura, N., Ono, S., Kojima, N., Inaba-Hasegawa, K., Sasaki, M., Usui, M., Iwasaki, T., Ando, H., Sawa, H., & Iwano, H. (2026). Phage cocktails containing a dual-receptor *Phikzvirus* suppress resistance evolution in *Pseudomonas aeruginosa*. Applied and Environmental Microbiology, 92(2), e02095–25. 10.1128/aem.02095-25

Gordillo Altamirano, F. L., & Barr, J. J. (2021). Unlocking the next generation of phage therapy: The key is in the receptors. Current Opinion in Biotechnology, 68, 115–123. 10.1016/j.copbio.2020.10.002

Grant, J. R., Enns, E., Marinier, E., Mandal, A., Herman, E. K., Chen, C., Graham, M., Van Domselaar, G., & Stothard, P. (2023). Proksee: In-depth characterization and visualization of bacterial genomes. Nucleic Acids Research, 51(W1), W484–W492. 10.1093/nar/gkad326

Gurevich, A., Saveliev, V., Vyahhi, N., & Tesler, G. (2013). QUAST: Quality assessment tool for genome assemblies. Bioinformatics, 29(8), 1072–1075. 10.1093/bioinformatics/btt086

Han, C., Tang, H., Ren, C., Zhu, X., & Han, D. (2016). Sero-Prevalence and Genetic Diversity of Pandemic V. parahaemolyticus Strains Occurring at a Global Scale. Frontiers in Microbiology, 7. 10.3389/fmicb.2016.00567

Hatfull, G. F., Dedrick, R. M., & Schooley, R. T. (2022). Phage Therapy for Antibiotic-Resistant Bacterial Infections. Annual Review of Medicine, 73(1), 197–211. 10.1146/annurev-med-080219-122208

Hockenberry, A. J., & Wilke, C. O. (2021). BACPHLIP: Predicting bacteriophage lifestyle from conserved protein domains. PeerJ, 9, e11396. 10.7717/peerj.11396

Hsu, T.-K., Chen, Y.-Y., Li, S.-W., Shih, H.-Y., Chou, H.-Y., Hsu, J. C.-K., Wang, H.-C., & Chen, L.-L. (2025). Characterization and genome analysis of a novel phage BP15 infecting Vibrio parahaemolyticus. Scientific Reports, 15(1), 2801. 10.1038/s41598-025-85513-1

Hyman, P., & Abedon, S. T. (2009). Practical Methods for Determining Phage Growth Parameters. In M. R. J. Clokie & A. M. Kropinski (Eds.), Bacteriophages (Vol. 501, pp. 175–202). Humana Press. 10.1007/978-1-60327-164-6_18

Jang, W. J., Kim, T.-Y., Lee, S.-J., Jeon, M.-H., Noh, D.-I., Lee, Y.-S., Kim, C.-H., Lim, E.-S., Lee, J. M., Lee, E.-W., & Hasan, Md. T. (2022). Identification and characterization of the novel bacteriophage BPVP-3325 for the biocontrol of Vibrio parahaemolyticus infection in seafood. Aquaculture, 561, 738669. 10.1016/j.aquaculture.2022.738669

Jiang, D., Han, H., Guo, Y., Zhang, R., Zhan, L., Zhou, Y., Qiao, X., Liu, H., Ma, X., Liu, J., Fu, P., Li, W. (2024). Epidemiological Characteristics of Sporadic Foodborne Diseases Caused by *Vibrio parahaemolyticus*—China, 2013–2022. China CDC Weekly, 6(51), 1354–1359. 10.46234/ccdcw2024.269

Jolley, K. A., Bray, J. E., & Maiden, M. C. J. (2018). Open-access bacterial population genomics: BIGSdb software, the PubMLST.org website and their applications. Wellcome Open Research, 3, 124. 10.12688/wellcomeopenres.14826.1

Jun, J. W., Kim, H. J., Yun, S. K., Chai, J. Y., & Park, S. C. (2014). Eating oysters without risk of vibriosis: Application of a bacteriophage against Vibrio parahaemolyticus in oysters. International Journal of Food Microbiology, 188, 31–35. 10.1016/j.ijfoodmicro.2014.07.007

Kim, M. K., Chen, Q., Echterhof, A., Pennetzdorfer, N., McBride, R. C., Banaei, N., Burgener, E. B., Milla, C. E., & Bollyky, P. L. (2024). A blueprint for broadly effective bacteriophage-antibiotic cocktails against bacterial infections. Nature Communications, 15(1), 9987. 10.1038/s41467-024-53994-9

Kropinski, A. M. (2018). Practical Advice on the One-Step Growth Curve. In M. R. J. Clokie, A. M. Kropinski, & R. Lavigne (Eds.), Bacteriophages (Vol. 1681, pp. 41–47). Springer New York. 10.1007/978-1-4939-7343-9_3

Kropinski, A. M., Mazzocco, A., Waddell, T. E., Lingohr, E., & Johnson, R. P. (2009). Enumeration of Bacteriophages by Double Agar Overlay Plaque Assay. In M. R. J. Clokie & A. M. Kropinski (Eds.), Bacteriophages (Vol. 501, pp. 69–76). Humana Press. 10.1007/978-1-60327-164-6_7

Langmead, B., & Salzberg, S. L. (2012). Fast gapped-read alignment with Bowtie 2. Nature Methods, 9(4), 357–359. 10.1038/nmeth.1923

Lee, J. H., Oh, M., & Kim, B. S. (2023). Phage biocontrol of zoonotic food-borne pathogen Vibrio parahaemolyticus for seafood safety. Food Control, 144, 109334. 10.1016/j.foodcont.2022.109334

Leprince, A., Somerville, V., Addablah, A. A., Morency, C., & Moineau, S. (2026). Phage host range: Determinants, dynamics and applications. Nature Reviews Microbiology, 24(8), 518–538. 10.1038/s41579-026-01306-x

Lesen, D., Nillian, E., & Thung, T. Y. (2025). Isolation, characterization, and application of a novel Vibrio parahaemolyticus bacteriophage from retail shrimp in Sarawak, Malaysia. Microbial Pathogenesis, 203, 107517. 10.1016/j.micpath.2025.107517

Letchumanan, V., Chan, K.-G., & Lee, L.-H. (2014). Vibrio parahaemolyticus: A review on the pathogenesis, prevalence, and advance molecular identification techniques. Frontiers in Microbiology, 5. 10.3389/fmicb.2014.00705

Li, H., & Durbin, R. (2009). Fast and accurate short read alignment with Burrows–Wheeler transform. Bioinformatics, 25(14), 1754–1760. 10.1093/bioinformatics/btp324

Li, H., Handsaker, B., Wysoker, A., Fennell, T., Ruan, J., Homer, N., Marth, G., Abecasis, G., Durbin, R., & 1000 Genome Project Data Processing Subgroup. (2009). The Sequence Alignment/Map format and SAMtools. Bioinformatics, 25(16), 2078–2079. 10.1093/bioinformatics/btp352

Li, N., Zeng, Y., Wang, M., Bao, R., Chen, Y., Li, X., Pan, J., Zhu, T., Hu, B., & Tan, D. (2022). Characterization of Phage Resistance and Their Impacts on Bacterial Fitness in Pseudomonas aeruginosa. Microbiology Spectrum, 10(5), e02072–22. 10.1128/spectrum.02072-22

Liu, B., Zheng, D., Zhou, S., Chen, L., & Yang, J. (2022). VFDB 2022: A general classification scheme for bacterial virulence factors. Nucleic Acids Research, 50(D1), D912–D917. 10.1093/nar/gkab1107

Liu, B., Zheng, T., Quan, R., Jiang, X., Tong, G., Wei, X., & Lin, M. (2022). Biological characteristics and genomic analysis of a novel Vibrio parahaemolyticus phage phiTY18 isolated from the coastal water of Xiamen China. Frontiers in Cellular and Infection Microbiology, 12, 1035364. 10.3389/fcimb.2022.1035364

Liu, S., Wang, W., Jia, T., Xin, L., Xu, T., Wang, C., Xie, G., Luo, K., Li, J., Kong, J., & Zhang, Q. (2023). *Vibrio parahaemolyticus* becomes lethal to post-larvae shrimp via acquiring novel virulence factors. Microbiology Spectrum, 11(6), e00492–23. 10.1128/spectrum.00492-23

Marchler-Bauer, A., Bo, Y., Han, L., He, J., Lanczycki, C. J., Lu, S., Chitsaz, F., Derbyshire, M. K., Geer, R. C., Gonzales, N. R., Gwadz, M., Hurwitz, D. I., Lu, F., Marchler, G. H., Song, J. S., Thanki, N., Wang, Z., Yamashita, R. A., Zhang, D., … Bryant, S. H. (2017). CDD/SPARCLE: Functional classification of proteins via subfamily domain architectures. Nucleic Acids Research, 45(D1), D200–D203. 10.1093/nar/gkw1129

McNair, K., Zhou, C., Dinsdale, E. A., Souza, B., & Edwards, R. A. (2019). PHANOTATE: A novel approach to gene identification in phage genomes. Bioinformatics, 35(22), 4537–4542. 10.1093/bioinformatics/btz265

Moraru, C., Varsani, A., & Kropinski, A. M. (2020). VIRIDIC—A Novel Tool to Calculate the Intergenomic Similarities of Prokaryote-Infecting Viruses. Viruses, 12(11), 1268. 10.3390/v12111268

Muzembo, B. A., Kitahara, K., Ohno, A., Khatiwada, J., Dutta, S., & Miyoshi, S.-I. (2024). Vibriosis in South Asia: A systematic review and meta-analysis. International Journal of Infectious Diseases, 141, 106955. 10.1016/j.ijid.2024.01.022

Nair, G. B., Ramamurthy, T., Bhattacharya, S. K., Dutta, B., Takeda, Y., & Sack, D. A. (2007). Global Dissemination of *Vibrio parahaemolyticus* Serotype O3:K6 and Its Serovariants. Clinical Microbiology Reviews, 20(1), 39–48. 10.1128/CMR.00025-06

Nayfach, S., Camargo, A. P., Schulz, F., Eloe-Fadrosh, E., Roux, S., & Kyrpides, N. C. (2021). CheckV assesses the quality and completeness of metagenome-assembled viral genomes. Nature Biotechnology, 39(5), 578–585. 10.1038/s41587-020-00774-7

Ondov, B. D., Treangen, T. J., Melsted, P., Mallonee, A. B., Bergman, N. H., Koren, S., & Phillippy, A. M. (2016). Mash: Fast genome and metagenome distance estimation using MinHash. Genome Biology, 17(1), 132. 10.1186/s13059-016-0997-x

Oromí-Bosch, A., Antani, J. D., & Turner, P. E. (2023). Developing Phage Therapy That Overcomes the Evolution of Bacterial Resistance. Annual Review of Virology, 10(1), 503–524. 10.1146/annurev-virology-012423-110530

Rotman, E., McClure, S., Glazier, J., Fuerte-Stone, J., Foldi, J., Erani, A., McGann, R., Arnold, J., Lin, H., Valaitis, S., & Mimee, M. (2024). Rapid design of bacteriophage cocktails to suppress the burden and virulence of gut-resident carbapenem-resistant Klebsiella pneumoniae. Cell Host & Microbe, 32(11), 1988–2003.e8. 10.1016/j.chom.2024.09.004

Sargen, M. R., & Bassler, B. L. (2026). *Vibrio parahaemolyticus* quorum sensing controls phage VP882 transmission. mBio, 17(6), e00737–26. 10.1128/mbio.00737-26

Schwengers, O., Jelonek, L., Dieckmann, M. A., Beyvers, S., Blom, J., & Goesmann, A. (2021). Bakta: Rapid and standardized annotation of bacterial genomes via alignment-free sequence identification: Find out more about Bakta, the motivation, challenges and applications, here. Microbial Genomics, 7(11). 10.1099/mgen.0.000685

Shen, Z., Zhang, X., Zhou, Y., Yang, M., Su, Y., & Peng, B. (2026). Analysis of antimicrobial resistance and virulence of Vibrio parahaemolyticus. Marine Pollution Bulletin, 222, 118927. 10.1016/j.marpolbul.2025.118927

Tan, C. W., Rukayadi, Y., Hasan, H., Abdul-Mutalib, N.-A., Jambari, N. N., Hara, H., Thung, T. Y., Lee, E., & Radu, S. (2021). Isolation and Characterization of Six Vibrio parahaemolyticus Lytic Bacteriophages From Seafood Samples. Frontiers in Microbiology, 12, 616548. 10.3389/fmicb.2021.616548

Tapia-Poza, S., Jurado-Tarifa, E., Guerrero-Lozano, I., Trujillo-Soto, T., Galán-Sánchez, F., Sánchez-Calvo, J. M., Triñanes-Fernández, J. A., Martínez-Urtaza, J., & Rodríguez-Iglesias, M. A. (2025). Emergence of Vibrio and related genera infections in a hotspot of climate risks, southern Spain, 2010–2023. One Health, 21, 101267. 10.1016/j.onehlt.2025.101267

Terzian, P., Olo Ndela, E., Galiez, C., Lossouarn, J., Pérez Bucio, R. E., Mom, R., Toussaint, A., Petit, M.-A., & Enault, F. (2021). PHROG: Families of prokaryotic virus proteins clustered using remote homology. NAR Genomics and Bioinformatics, 3(3), lqab067. 10.1093/nargab/lqab067

Thammatinna, K., Sinprasertporn, A., Naknaen, A., Samernate, T., Nuanpirom, J., Chanwong, P., Somboonwiwat, K., Pogliano, J., Sathapondecha, P., Thawonsuwan, J., Nonejuie, P., & Chaikeeratisak, V. (2023). Nucleus-forming vibriophage cocktail reduces shrimp mortality in the presence of pathogenic bacteria. Scientific Reports, 13(1), 17844. 10.1038/s41598-023-44840-x

Van Der Graaf-van Bloois, L., Chen, H., Wagenaar, J. A., & Zomer, A. L. (2023). Development of Kaptive databases for Vibrio parahaemolyticus O- and K-antigen genotyping. Microbial Genomics, 9(5). 10.1099/mgen.0.001007

Vandeputte, M., Coppens, S., Bossier, P., Vereecke, N., & Vanrompay, D. (2024). Genomic mining of Vibrio parahaemolyticus highlights prevalence of antimicrobial resistance genes and new genetic markers associated with AHPND and tdh + /trh + genotypes. BMC Genomics, 25(1), 178. 10.1186/s12864-024-10093-9

Wang, Q., Li, Q., Ouyang, F., Ke, B., Jiang, S., Liu, J., Yan, J., Li, B., Tan, W., & He, D. (2025). Molecular epidemiology and antimicrobial resistance of Vibrio parahaemolyticus isolates from the Pearl River Delta region, China. International Journal of Food Microbiology, 429, 111025. 10.1016/j.ijfoodmicro.2024.111025

Wong, H., Wang, T.-Y., Yang, C.-W., Tang, C.-T., Ying, C., Wang, C.-H., & Chang, W.-H. (2019). Characterization of a lytic vibriophage VP06 of Vibrio parahaemolyticus. Research in Microbiology, 170(1), 13–23. 10.1016/j.resmic.2018.07.003

Wood, D. E., Lu, J., & Langmead, B. (2019). Improved metagenomic analysis with Kraken 2. Genome Biology, 20(1), 257. 10.1186/s13059-019-1891-0

Xihui, Z., Junshan, H., Jiayin, X., Luqi, T., Pei, L., Wei, J., & Wei, Z. (2025). Infection and resistance mechanisms of phage vB_VpM-PP270 in Vibrio parahaemolyticus via capsular polysaccharide. iScience, 28(11), 113811. 10.1016/j.isci.2025.113811

Yang, M., Chen, H., Huang, Q., Xie, Z., Liu, Z., Zhang, J., Ding, Y., Chen, M., Xue, L., Wu, Q., & Wang, J. (2022). Characterization of the Novel Phage vB_VpaP_FE11 and Its Potential Role in Controlling Vibrio parahaemolyticus Biofilms. Viruses, 14(2), 264. 10.3390/v14020264

Ye, Y., Chen, H., Huang, Q., Huang, S., He, J., Zhang, J., Wu, Q., Li, X., Hu, W., & Yang, M. (2022). Characterization and Genomic Analysis of Novel Vibrio parahaemolyticus Phage vB_VpaP_DE10. Viruses, 14(8), 1609. 10.3390/v14081609

Yin, Y., Ni, P., Liu, D., Yang, S., Almeida, A., Guo, Q., Zhang, Z., Deng, L., & Wang, D. (2019). Bacteriophage potential against Vibrio parahaemolyticus biofilms. Food Control, 98, 156–163. 10.1016/j.foodcont.2018.11.034

Yoo, S., Lee, K.-M., Kim, N., Vu, T. N., Abadie, R., & Yong, D. (2024). Designing phage cocktails to combat the emergence of bacteriophage-resistant mutants in multidrug-resistant *Klebsiella pneumoniae*. Microbiology Spectrum, 12(1), e01258–23. 10.1128/spectrum.01258-23

You, H. J., Lee, J. H., Oh, M., Hong, S. Y., Kim, D., Noh, J., Kim, M., & Kim, B. S. (2021). Tackling Vibrio parahaemolyticus in ready-to-eat raw fish flesh slices using lytic phage VPT02 isolated from market oyster. Food Research International, 150, 110779. 10.1016/j.foodres.2021.110779

Zhang, H., Yang, Z., Zhou, Y., Bao, H., Wang, R., Li, T., Pang, M., Sun, L., & Zhou, X. (2018). Application of a phage in decontaminating Vibrio parahaemolyticus in oysters. International Journal of Food Microbiology, 275, 24–31. 10.1016/j.ijfoodmicro.2018.03.027

Zhang, J., Zhan, C., Sun, Y., Pan, T., & Zhou, X. (2025). Exploring the efficacy of bacteriophage cocktails for mitigating Vibrio contamination within the seafood production chain: A feasible approach to microbial risk management. Food Control, 177, 111424. 10.1016/j.foodcont.2025.111424

Zimmermann, L., Stephens, A., Nam, S.-Z., Rau, D., Kübler, J., Lozajic, M., Gabler, F., Söding, J., Lupas, A. N., & Alva, V. (2018). A Completely Reimplemented MPI Bioinformatics Toolkit with a New HHpred Server at its Core. Journal of Molecular Biology, 430(15), 2237–2243. 10.1016/j.jmb.2017.12.007

